# Developmental dyslexia and attention-deficit/hyperactivity disorder in children: cognitive and neuroanatomical mechanisms of co-occurrence

**DOI:** 10.64898/2026.12.20.775605

**Authors:** Nilgoun Bahar, Ezra Mauer, Nick Wellman, Maya Bardorf, Ally Radford, Sarah M. Inkelis, Pedro Pinheiro-Chagas, Aaron W. Scheffler, Simone Sacco, Andreas M. Rauschecker, Zachary Miller, Christa W. Pereira, Maria Luisa Mandelli, Maria Luisa Gorno-Tempini

## Abstract

**Introduction:** Developmental dyslexia (DD) and attention-deficit/hyperactivity disorder (ADHD) frequently co-occur, yet the neurocognitive basis of this overlap remains unclear. We examined shared and distinct neuropsychological and white matter correlates of DD, ADHD, and their co-occurrence in children and adolescents.

**Methods:** Participants aged 7–17 years (N=207; 99 DD, 68 DD+ADHD, 20 ADHD, 20 typically developing [TD]) completed reading, neuropsychological, and diffusion-weighted MRI assessments. Clinical groups were compared using ANCOVAs; fractional anisotropy (FA) in prespecified tracts was examined using 2×2 factorial ANCOVAs testing DD × ADHD effects.

**Results:** Reading and spelling performance was comparable in DD and DD+ADHD, both groups performed below ADHD, except for reading comprehension. Both DD groups showed lower phonological performance than ADHD, whereas both ADHD groups showed lower visual processing speed than DD. DD × ADHD interactions emerged in six pathways. DD+ADHD did not differ significantly from DD in any tract, whereas ADHD showed lower FA than DD+ADHD in the left IFOF, right ILF, and frontostriatal tracts. Both DD groups showed lower left IFOF FA than TD. ADHD main effects indicated lower FA in three right-hemisphere tracts (SLF, AF, IFOF); no DD main effects emerged.

**Conclusion:** Co-occurring ADHD was not associated with greater reading impairment in DD but combined DD-related phonological difficulties with ADHD-related weaknesses in visual processing speed. White matter findings did not support a simple additive model, revealing patterns that varied with DD and ADHD status. ADHD was associated predominantly with right-lateralized differences in white matter microstructure, consistent with involvement of attentional and visuospatial processing.

## 1. INTRODUCTION

Developmental dyslexia (DD) and attention-deficit/hyperactivity disorder (ADHD) are common neurodevelopmental conditions, each affecting approximately 5–10% of school-age children (Polanczyk et al., 2007; Yang et al., 2022). ADHD symptoms are frequently observed among children with reading difficulties, with estimates of their (bidirectional) overlap reaching up to 40% depending on diagnostic criteria and sampling methods (DuPaul et al., 2013; Sexton et al., 2012; Willcutt & Pennington, 2000). This substantial co-occurrence has motivated the hypothesis that DD and ADHD share etiological risk factors (van Bergen et al., 2025), consistent with evidence of overlap at both genetic (Ciulkinyte et al., 2025) and cognitive levels (McGrath et al., 2011; Willcutt et al., 2005, 2010). However, shared and distinct cognitive profiles across DD, ADHD, and their co-occurrence remain incompletely characterized, and their neurobiological overlap has received considerably less attention than DD and ADHD separately.

DD is characterized by persistent difficulties in word reading and spelling involving accuracy and/or speed, despite instruction that is effective for the individual’s peers (International Dyslexia Association [IDA], 2025). Despite substantial heterogeneity in DD (Pinheiro-Chagas et al., 2026; Wolf et al., 2024), difficulties in phonological awareness and related phonological processing skills, including verbal short-term memory, are common, although not universal (Peterson & Pennington, 2012; Ramus, 2003; Lukic et al., 2025). Difficulties in rapid automatized naming are also characteristic of DD, with object naming particularly relevant early in development and alphanumeric naming becoming increasingly important as letter and number knowledge is automatized (Araújo & Faísca, 2019; Norton & Wolf, 2012). ADHD, in contrast, is characterized by persistent and developmentally inappropriate levels of inattention and/or hyperactivity-impulsivity (Faraone et al., 2021). DD and ADHD have each been associated with weaknesses in processing speed and aspects of executive functioning (Al Dahhan et al., 2022; Lewandowska et al., 2014; McGrath et al., 2011; Smith-Spark & Gordon, 2022), raising the question of whether their co-occurrence reflects shared vulnerability, an additive combination of condition-specific features, or a distinct cognitive phenotype.

The multiple-deficit hypothesis proposes that DD and ADHD co-occur because they arise from partly overlapping risk factors across multiple levels of analysis (Pennington, 2006). Within this framework, DD is more strongly associated with phonological difficulties and ADHD with inhibitory control difficulties, whereas processing speed represents a shared vulnerability (Willcutt et al., 2010; McGrath et al., 2011). In contrast, the cognitive subtype hypothesis proposes that co-occurring DD+ADHD constitutes a qualitatively distinct phenotype not fully explained by the additive combination of either condition alone. Consistent with this possibility, rapid automatized naming has been reported to be disproportionately affected in DD+ADHD relative to single-diagnosis groups (Rucklidge & Tannock, 2002), although other studies have instead found largely additive cognitive profiles (Willcutt et al., 2005).

Neuroanatomically, DD has been associated with differences in a predominantly left-lateralized reading network encompassing temporoparietal, occipitotemporal, and inferior frontal regions (Linkersdörfer et al., 2012; Richlan, 2012; Shaywitz et al., 2006). Diffusion MRI studies have particularly implicated dorsal pathways connecting these regions, including the left arcuate fasciculus (AF) and superior longitudinal fasciculus (SLF), with additional evidence implicating ventral pathways such as the inferior longitudinal fasciculus (ILF) and inferior fronto-occipital fasciculus (IFOF; Martins et al., 2024; Pinar et al., 2025; Steinbrink et al., 2008; Vandermosten et al., 2012, 2015; Zhao et al., 2016). ADHD has likewise been associated with differences in white matter pathways supporting attention and executive control, including frontostriatal pathways, the SLF, and the corpus callosum (Bu et al., 2021; de Zeeuw et al., 2012; Cao et al., 2010; Chiang et al., 2015, 2016; Chuang et al., 2013; Fuelscher et al., 2023). These differences are commonly examined using fractional anisotropy (FA), a diffusion-derived measure sensitive to white matter microstructural organization (Seehaus et al., 2015).

Far less is known about the neurobiology of co-occurring DD and ADHD. Meta-analytic comparisons of the separate DD and ADHD literatures have investigated potential neuroanatomical overlap between the conditions (Liloia et al., 2022; McGrath & Stoodley, 2019), while the relatively few studies directly examining co-occurring DD+ADHD groups have reported structural and functional differences involving regions associated with reading and executive control networks (Goradia et al., 2016; Langer et al., 2019). To our knowledge, only one diffusion MRI study has directly examined DD+ADHD, reporting lower FA in the SLF bilaterally relative to typically developing controls, with the DD group showing intermediate values (Slaby et al., 2023). Thus, whether white matter characteristics in DD+ADHD reflect DD-related and/or ADHD-related features, their combination, or a distinct pattern remains unclear.

The present study examined shared and condition-specific cognitive and white matter correlates of DD, ADHD, and DD+ADHD in 207 children and adolescents aged 7–17 years, using comprehensive neuropsychological assessment and diffusion MRI. We expected distinct but partially overlapping cognitive profiles across groups. DD was expected to show primarily phonological difficulties, with additional weaknesses in verbal working memory and processing speed but relatively preserved executive control. ADHD was expected to show primarily cognitive control difficulties, with additional weaknesses in working memory and processing speed but relatively preserved phonological processing. We hypothesized the DD+ADHD group to show a combined profile of DD-related phonological and ADHD-related cognitive control difficulties. For FA outcomes, we expected DD-related differences to predominate in left hemisphere reading and language pathways and ADHD-related differences in more distributed pathways associated with attentional and executive systems. Significant DD × ADHD interactions would indicate features of DD+ADHD not readily explained by additive effects of the two conditions.

## 2. METHODS

### 2.1 Participant recruitment and eligibility

Participants were selected from the University of California, San Francisco (UCSF) Dyslexia Center from a cohort of 351 children and adolescents with available Behavior Assessment System for Children, Second Edition (BASC-2; Reynolds & Kamphaus, 2004) or Third Edition (BASC-3; Reynolds & Kamphaus, 2015) parent report data and diffusion MRI data. Participants across clinical groups were recruited through a referral network, which included primarily local specialized schools serving children with language- and learning-based difficulties as well as some non-partner/community referrals, and were characterized as having persistent reading difficulties (Catts et al., 2024). Diagnoses were determined by a multidisciplinary consensus of licensed clinicians at the UCSF Dyslexia Center based on review of available prior assessment reports, together with parent intake forms, multidisciplinary assessment and current diagnostic criteria (see Section 2.2). TD children were recruited through community outreach at the Center.

General exclusion criteria were: (1) history of brain injury or seizures, confirmed or suspected diagnosis of autism spectrum disorder, or known genetic syndromes; (2) uncorrected sensory impairments; (3) significant perinatal complications; or (4) lower general cognitive ability, defined as a standard score below the 9th percentile on both the Matrix Reasoning subtest of the Wechsler Abbreviated Scale of Intelligence (WASI; Wechsler, 1999) and the Receptive One-Word Picture Vocabulary Test–Fourth Edition (ROWPVT-4; Martin & Brownell, 2011). Additional exclusions were applied following neuroimaging processing and quality control (see Section 2.5).

Following consensus multidisciplinary evaluations, participants were classified into four groups: DD without ADHD (DD group), co-occurring DD and ADHD (DD+ADHD group), ADHD without DD (ADHD group), and typically developing controls (TD group).

### 2.2 Neuropsychological assessment

Participants completed a multidisciplinary assessment at the UCSF Dyslexia Center, including neurological and neuropsychological evaluations conducted across multiple sessions. The assessment battery evaluated cognitive domains relevant to reading development, including oral language, memory, executive functioning, processing speed, and visuospatial abilities. TD participants did not complete the full clinical evaluation; therefore, extended neuropsychological measures beyond reading and spelling measures are reported only for the three clinical groups (DD, DD+ADHD, and ADHD). These measures included:

#### Phonological awareness

Phonological awareness was assessed using the Sound Awareness subtest of the Woodcock-Johnson IV Tests of Oral Language (WJ-IV OL; Schrank et al., 2014b), which includes rhyming (identifying and producing rhyming words) and deletion (removing specified sounds from words) tasks.

#### Short-term and working memory

Verbal and visuospatial short-term and working memory were assessed using Nonword Repetition, Memory for Words, and Sentence Repetition from the WJ-IV Tests of Cognitive Abilities (WJ-IV COG; Schrank et al., 2014b), Digit Span Forward and Backward from the Wechsler Intelligence Scale for Children–Fourth Edition (WISC-IV; Wechsler, 2003), and Spatial Span Forward and Backward from the WISC-IV. Forward-span measures primarily assessed the short-term maintenance of verbal or visuospatial information, whereas backward-span measures placed additional demands on working memory. Sentence Repetition additionally draws on expressive language abilities, including lexical and syntactic processing (Klem et al., 2015).

#### Episodic memory

Verbal episodic memory was assessed using Short-Delay Free Recall from the California Verbal Learning Test–Children’s Version (CVLT-C; Delis et al., 1994). Visual episodic memory was assessed using the 3-minute Figure Recall condition of the Rey Complex Figure Test (RCFT; Meyers & Meyers, 1995).

#### Processing speed

Verbal processing speed and lexical access were assessed using Rapid Picture Naming from the WJ-IV OL (Schrank et al., 2014b). Visual processing speed was assessed using the Children’s Color Trails Test 1 (CCTT-1; Llorente et al., 2003), Coding and Symbol Search from the WISC-IV (Wechsler, 2003), and the Naming condition of the NEPSY-II Inhibition subtest (Korkman et al., 2007).

#### Executive functions

Executive functions were assessed across three domains: Generativity, inhibition, and cognitive flexibility. Verbal generativity was assessed using the Initial Letter (Phonemic) Fluency and Semantic Fluency conditions of the NEPSY-II Word Generation subtest (Korkman et al., 2007), whereas visual generativity was assessed using Condition 1 of the Delis-Kaplan Executive Function System (D-KEFS) Design Fluency subtest (Delis et al., 2001). Inhibition was assessed using the Inhibition condition of the NEPSY-II Inhibition subtest, and cognitive flexibility was assessed using the Switching condition of NEPSY-II Inhibition and the Children’s Color Trails Test 2 (CCTT-2; Llorente et al., 2003).

#### Visuospatial functioning

Visuospatial functioning was assessed using the Beery-Buktenica Developmental Test of Visual-Motor Integration (Beery VMI; Beery et al., 2010) and Judgment of Line Orientation (JLO; Benton et al., 1983), which assessed visuomotor integration and visuospatial perception and orientation, respectively.

### 2.3 Diagnostic classification

#### DD criteria

DD was defined as having a parent- and educator-reported history of persistent reading difficulties relative to grade level and other academic abilities, accompanied by academic distress and not attributable to intellectual disability, limited English exposure, or inadequate instruction. Classification additionally required performance below the 25th percentile on at least one standardized measure of timed or untimed single-word or pseudoword reading (Test of Word Reading Efficiency–Second Edition [TOWRE-2], Torgesen et al., 2012; Woodcock-Johnson IV Tests of Achievement [WJ-IV ACH], Schrank et al., 2014), passage-level reading fluency, or reading comprehension (Gray Oral Reading Tests–Fifth Edition [GORT-5], Wiederholt & Bryant, 2012). Children whose reading scores were above the 25th percentile could also be classified as DD if at least one normed reading score was more than two standard deviations below their estimated cognitive ability (as indexed by Matrix Reasoning (WASI; Wechsler, 1999) and/or receptive vocabulary (ROWPVT-4; Martin & Brownell, 2011). The 25th percentile cutoff was selected to increase sensitivity because most participants were recruited from specialized schools and had already received extensive reading intervention.

#### ADHD criteria

An ADHD-consistent profile was determined according to clinical best practice guidelines by integrating multiple sources of clinical information, including parent interview, prior clinical reports, standardized parent-report measures of ADHD symptomatology, and behavioral observations during assessment (Wolraich et al., 2019). Classification required a parent-reported BASC-2 or BASC-3 Attention Problems and/or Hyperactivity T-score in the At-Risk (T = 60–69) or Clinically Significant range (T ≥ 70), together with converging clinical evidence of persistent inattention and/or hyperactivity-impulsivity affecting functioning across settings. Symptoms were evaluated in the context of the broader multidisciplinary assessment to ensure that they were not better explained by another primary condition, such as clinically significant anxiety. Sensitivity analyses indicated that reported BASC-2/BASC-3 differences in Attention Problems and Hyperactivity T-scores did not change clinical-range categorization for any participant in either ADHD group (Reynolds & Kamphaus, 2015; see Section 3.1). For a subset of participants, additional data from the Vanderbilt ADHD Diagnostic Parent Rating Scale (Wolraich et al., 2003) were available and are reported descriptively to further characterize the ADHD groups.

#### DD+ADHD criteria

Participants were classified as DD+ADHD if they met both DD and ADHD classification criteria described above.

#### TD criteria

TD participants were included if they had no history of ADHD, learning and other neurodevelopmental differences, neurological conditions, or psychiatric diagnoses according to parent report. They were also required to have scores above the 25th percentile on standardized reading and spelling measures and no clinical elevations on BASC-2/BASC-3 Attention Problems and Hyperactivity subscales.

### 2.4 MRI data acquisition

MRI data were collected at the UCSF Neuroscience Imaging Center using a 3T Siemens Magnetom Prisma scanner with a 64-channel head coil. High-resolution T_1_-weighted images were acquired using a magnetization-prepared rapid gradient-echo (MPRAGE) sequence (160 sagittal slices, TR = 2300 ms; TE = 2.9 ms; TI = 900 ms; FA = 9°; FoV read = 256 mm; FoV phase = 93.8% ; and voxel size = 1-mm isotropic).

Diffusion-weighted images were acquired using a single-shot spin-echo echo-planar imaging (SE-EPI) sequence (69 contiguous axial slices, in-plane resolution = 2×2 mm²; TR/TE = 2420/72.2 ms; flip angle = 85°; FoV read = 220 mm; FoV phase = 100%). The diffusion protocol included 96 diffusion-weighted directions at b = 2500 s/mm², 64 at b = 1000 s/mm², 30 at b = 500 s/mm², with iPAT acceleration = 2 and multiband acceleration = 3. Additional b = 0 images were acquired, including acquisitions with reversed phase-encoding directions (AP and PA) for distortion correction.

MRI data were visually inspected for artifacts, excessive motion, and incidental findings by neuroradiologists. Participants were excluded if scans were unusable due to motion/artifact, acquisition was incomplete, or preprocessing could not be completed successfully.

### 2.5 Diffusion MRI processing and tractography

Preprocessing of the diffusion MRI was performed using QSIPrep v0.18.0, based on Nipype v1.8.6 (Gorgolewski et al., 2011, 2017). For structural preprocessing, T_1_-weighted images were corrected for intensity nonuniformity using N4BiasFieldCorrection (ANTs v2.4.3; Tustison et al., 2010), aligned to AC–PC space via affine registration to the MNI152NLin2009cAsym template, nonlinearly registered using SyN (`antsRegistration`), brain-extracted with SynthStrip (Hoopes et al., 2022), and segmented with SynthSeg (Billot et al., 2023) in FreeSurfer v7.3.1. Diffusion-weighted preprocessing included MP-PCA denoising (`dwidenoise`, MRtrix3; Veraart et al., 2016), intensity normalization, and B1 bias correction (`dwibiascorrect`, N4 algorithm). Susceptibility-induced distortions were corrected using FSL TOPUP based on the reversed phase-encoding *b* = 0 images. Eddy-current distortions and head motion were subsequently corrected using FSL eddy (FSL v6.0.5.1; Andersson & Sotiropoulos, 2016) including outlier detection and replacement. Data were resampled to AC-PC space (1.2-mm isotropic voxels), and framewise displacement (FD) was computed as a motion metric (Power et al., 2014).

Whole-brain tractography was performed in MRtrix3 (Tournier et al., 2019) using fiber orientation distributions derived from multi-shell, multi-tissue constrained spherical deconvolution (MSMT-CSD; Jeurissen et al., 2014). Tissue-specific response functions were estimated using the Dhollander algorithm (Dhollander et al., 2016) and intensity-normalized using `mtnormalize` (Raffelt et al., 2017). One million probabilistic streamlines were generated using the iFOD2 algorithm (Tournier et al., 2010; length 30-250 mm; step size 0.5 mm; curvature ≤ 45°; FOD cutoff 0.05).

Twenty white matter pathways were examined: eight association/projection tracts bilaterally (*N* = 16; AF and its posterior segment (pAF), SLF, frontal aslant tract (FAT), ILF, IFOF, uncinate fasciculus (UF), and frontostriatal tracts) and four corpus callosum segments (anterior frontal, superior frontal, posterior parietal, and superior parietal). These pathways were segmented using pyAFQ (Yeatman et al., 2012) based on atlas-defined inclusion/exclusion ROIs (Wakana et al., 2004) and refined using probabilistic tract maps (Hua et al., 2008). For pathways not available as standard pyAFQ bundles, custom tract definitions were implemented using predefined tract-specific waypoint ROIs and population-probability maps from the DSI Studio HCP1065 tractography atlas (Yeh, 2022). For the FAT, waypoint ROIs included the inferior frontal gyrus and the ventral portion of the precentral gyrus at one endpoint, and the superior frontal gyrus and supplementary motor cortex at the other, defined separately in each hemisphere. For the fronto-striatal tracts, waypoint ROIs included the inferior frontal regions, the medial frontal cortex, and the frontal pole at one endpoint, and the caudate nucleus and putamen at the other end.

Microstructural properties were quantified along each white matter pathway using the Diffusion Imaging in Python (DIPY) library (Garyfallidis et al., 2014). A diffusion tensor (DT) model was fitted voxel-wise, and mean diffusion values were sampled along 100 equidistant nodes per tract. To reduce partial-volume effects and endpoint variability, the outer 10% of nodes at each end of each tract were excluded, and analyses were restricted to the middle 80% of each tract profile. Diffusion tensor derived indices included fractional anisotropy (FA), mean diffusivity (MD), axial diffusivity (AD), and radial diffusivity (RD; Basser et al., 1994; Pierpaoli & Basser, 1996). For each participant, tract-level DT measures were calculated as the mean across the central 80 nodes. Whole-brain measures included estimated total intracranial volume (eTIV) extracted from FreeSurfer and global FA (gFA), computed by averaging FA values within a binarized white matter mask per participant derived from FreeSurfer anatomical segmentation.

### 2.6 Statistical analysis

All analyses were conducted in R (version 4.3.2; R Core Team, 2023).

#### 2.6.1 Neuropsychological and questionnaire measures

Standardized reading, spelling, and neuropsychological outcomes were compared across the DD, ADHD, and DD+ADHD groups using separate one-way analyses of covariance (ANCOVAs), with age and sex as covariates of no interest. Significant omnibus group effects were followed by Tukey-adjusted pairwise comparisons among the DD, ADHD, and DD+ADHD groups (Tukey, 1949).

Standardized BASC questionnaire scores, available across all four groups, were analyzed using 2 × 2 factorial ANCOVAs with DD status (DD−/DD+), ADHD status (ADHD−/ADHD+), and their interaction as predictors, with age and sex as covariates of no interest. Significant DD × ADHD interactions were followed by pairwise comparisons with Holm-adjusted *p*-values (Holm, 1979). When the interaction was not significant, main effects of DD and ADHD status were examined.

#### 2.6.2 Neuroimaging measures

Mean FA for each of the 20 prespecified white-matter tracts was analyzed using 2 × 2 factorial ANCOVAs with DD status, ADHD status, and their interaction as predictors, accounting for age, sex, eTIV, and in-scanner motion. Given the number of anatomically distinct white matter tracts examined, we sought to identify group effects that were robust to multiple testing across these tracts. Accordingly, we used a hierarchical testing approach (Dmitrienko et al., 2006; Yekutieli, 2008), reflecting our primary interest in whether the association between DD and white matter microstructure (FA) differed based on ADHD status. First, DD × ADHD interactions were tested across all 20 tracts, with Benjamini–Hochberg false discovery rate (FDR) correction applied across the 20 interaction tests at *q* = .05 (Benjamini & Hochberg, 1995). Six tracts showed an FDR-significant DD × ADHD interaction; these interactions were followed by post hoc pairwise comparisons with Holm-adjusted *p*-values (Holm, 1979). For the remaining 14 tracts without an FDR-significant interaction, main effects of DD and ADHD were subsequently evaluated, with FDR correction applied across the main effect tests at *q* = .05. For tracts showing an FDR-significant FA interaction or main effect, follow-up analyses of MD, AD, and RD were conducted to further characterize the underlying diffusion profile.

Prior to analyses, mean FA values were screened for outliers and distributional characteristics, and values exceeding ±2.5 standard deviations from the relevant group mean were excluded. We then screened for homogeneity of variance across groups using Levene’s test (Levene, 1960). Where evidence of heteroskedasticity was observed (four tracts), we fit generalized least squares models allowing separate residual variances for each group.

## 3. RESULTS

From the initial cohort of 351 participants, 144 were excluded prior to final analyses. Exclusions were due to a history of seizures (*n* = 6), confirmed or suspected autism diagnosis (*n* = 12), prenatal alcohol exposure (*n* = 6), low general cognitive ability (*n* = 25), or diagnosis of another neurodevelopmental condition not meeting criteria for DD and/or ADHD (*n* = 43). Additional exclusions related to data completeness and neuroimaging quality included incomplete behavioral testing (*n* = 1), incomplete MRI acquisition (*n* = 7), excessive in-scanner motion (*n* = 15), and unusable MRI data (*n* = 5). Finally, TD siblings of participants with DD and/or ADHD (*n* = 9) were excluded from the control group because their familial relationship precluded their inclusion as independent typically developing controls. Participants whose MRI data were acquired on a Siemens Trio rather than Prisma scanner (*n* = 15) were also excluded. The final cohort included 207 participants.

### 3.1 Demographics

Demographic characteristics are summarized in Table 1. Groups did not differ significantly in age, *F*(3, 203) = 1.34, *p* = .264, handedness (Fisher’s exact test, *p* = .549), median household income, *H*(3) = 3.55, *p* = .315, or general cognitive ability (WASI Matrix Reasoning, *F*(3, 201) = 1.16, *p* = .327; ROWPVT-4, *F*(3, 179) = 0.22, *p* = .882). Sex distribution differed across groups, χ²(3) = 9.13, *p* = .027: males and females were equally represented in DD (50% male), whereas males predominated in DD+ADHD (60%) and ADHD (75%) and females in TD (65%). Participants with ADHD were instructed to continue their usual prescribed medication regimen during testing. At the time of testing, 51.5% of the DD+ADHD group and 65.0% of the ADHD group were taking medication for ADHD; medication use did not differ significantly between groups, χ²(1) = 1.14, *p* = .285. Finally, 94 participants (45.4%) completed the BASC-2 and 113 (54.6%) completed the BASC-3. BASC edition did not differ across diagnostic groups, χ²(3) = 4.02, *p* = .259, and a cross-edition sensitivity analysis confirmed that potential edition-related score differences did not alter any participant’s final ADHD classification (Appendix A).

**Table 1.** Demographic information per group.

|  | **TD<br>(*n* = 20)** | **DD<br>(*n* = 99)** | **DD+ADHD<br>(*n* = 68)** | **ADHD<br>(*n* = 20)** | ***p*** |
|---|---|---|---|---|---|
| Mean age (± SEM) | 11.6 ± 0.53 | 11.4 ± 0.22 | 11.0 ± 0.23 | 11.9 ± 0.45 | .264 |
| Age range (Y;M) | 8;1 – 17;2 | 7;4 – 17;6 | 7;4 – 16;2 | 8;3 – 15;5 | n.s |
| % Male (N) | 35% (7) | 50% (50) | 60% (41) | 75% (15) | **.027** |
| % Right-handed (N) | 95% (19) | 91% (91) | 86% (59) | 90% (18) | .549 |
| General cognitive ability |  |  |  |  |  |
| ROWPVT-4<sup>1</sup> | -- | 111.85 ± 1.40 | 112.38 ± 1.85 | 110.11 ± 3.64 | .882 |
| WASI Matrix Reasoning<sup>2</sup> | 56.30 ± 1.54 | 53.55 ± 0.76 | 52.91 ± 0.88 | 52.68 ± 1.80 | .327 |
| Median household income (range)**\*** | 11 (6 – 15) | 13 (5 – 15) | 12 (6 – 15) | 13 (8 – 15) | .315 |
| % Taking medication for ADHD at time of testing (N) | -- | -- | 51.5% (35) | 65% (13) | .285 |
| Race & ethnicity (%) |  |  |  |  |  |
| Asian / Pacific Islander | 25% | 2% | 7% | 5% | -- |
| African American / Black | -- | 1% | 3% | -- | -- |
| Caucasian / European American | 60% | 62% | 55% | 45% | -- |
| Latino / Hispanic American | -- | 4% | 3% | -- | -- |
| Multiracial / Multiethnic | 15% | 17% | 20% | 15% | -- |
| Other | -- | 3% | -- | 10% | -- |
| NA | -- | 10% | 10% | 25% | -- |

*Note*: Age is presented in years as mean ± standard error of mean (*SEM*). <sup>1</sup>Standard score (*M* = 100, *SD* = 15); <sup>2</sup>T-score (*M* = 50, *SD* = 10). **\***Median household income is reported on a 17-level ordinal scale (<\$10,000 to >\$500,000). Significant group differences are shown in boldface.

### 3.2 Neuropsychological and questionnaire results

#### 3.2.1 Reading and spelling

Reading and spelling performance was similar between the DD and DD+ADHD groups across all measures, with both groups performing significantly below the ADHD group (Fig. 1, Table 2). Reading comprehension was the only exception in which all three groups performed in the low-average range, with no significant group differences, F(2, 178) = 0.52, *p* = .593. Scores in the ADHD group were generally within the average range, whereas both DD groups showed low-average to below-average performance across timed word reading, *F*(2, 180) = 7.04, *p* = .001, timed pseudoword reading, *F*(2, 179) = 10.32, *p* < .001, word spelling, *F*(2, 177) = 10.15, *p* < .001, and passage-level reading accuracy, *F*(2, 178) = 3.58, *p* = .029, reading rate, *F*(2, 178) = 6.61, *p* = .001, and reading fluency, *F*(2, 178) = 5.04, *p* = .007. Untimed pseudoword reading, *F*(2, 177) = 8.27, *p* < .001, and pseudoword spelling scores, *F*(2, 179) = 6.00, *p* = .003, were relatively higher and close to the average range in DD and DD+ADHD groups.

**Fig. 1.**
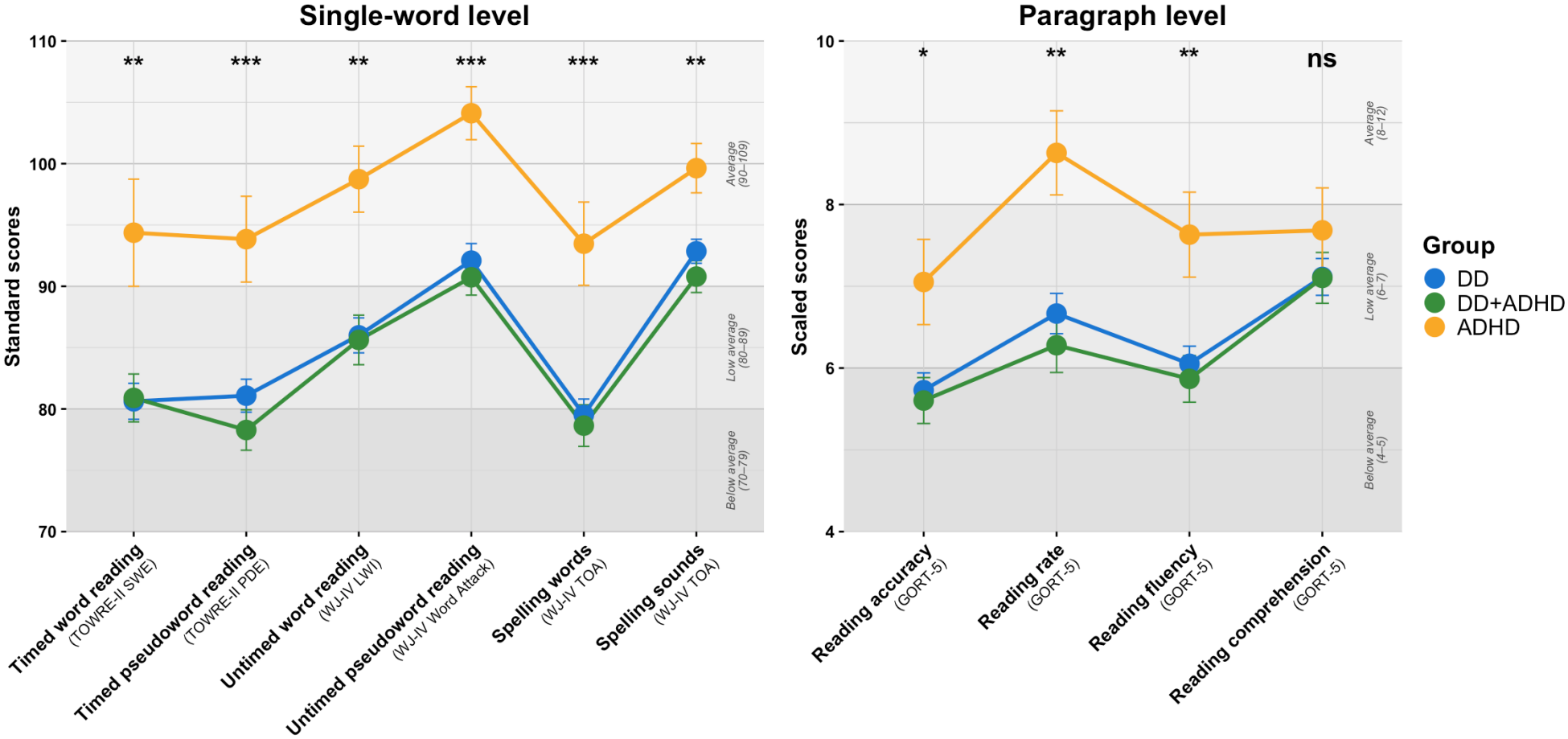
Reading and spelling performance by group. Mean normed scores ± standard error of the mean (SEM) are shown. Standard scores: *M* = 100, *SD* = 15; scaled scores: *M* = 10, *SD* = 3. Asterisks indicate significant omnibus group effects, with Tukey-adjusted post hoc pairwise comparisons showing significantly lower scores in the two DD groups than the ADHD group (*p* ≤ .05 *, *p* ≤ .01 **, *p* ≤ .001 ***).

**Table 2.**
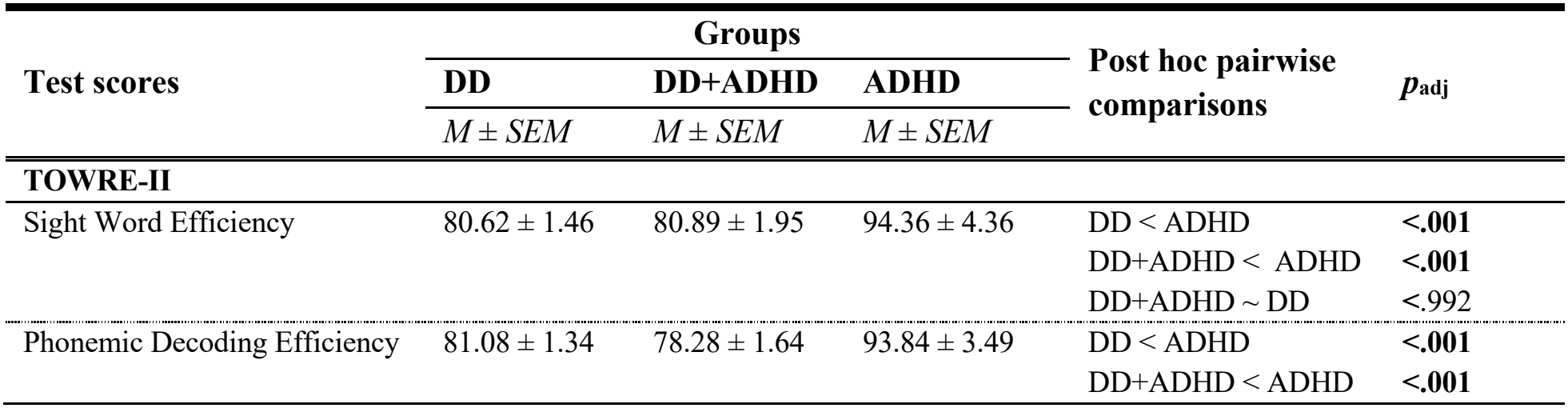
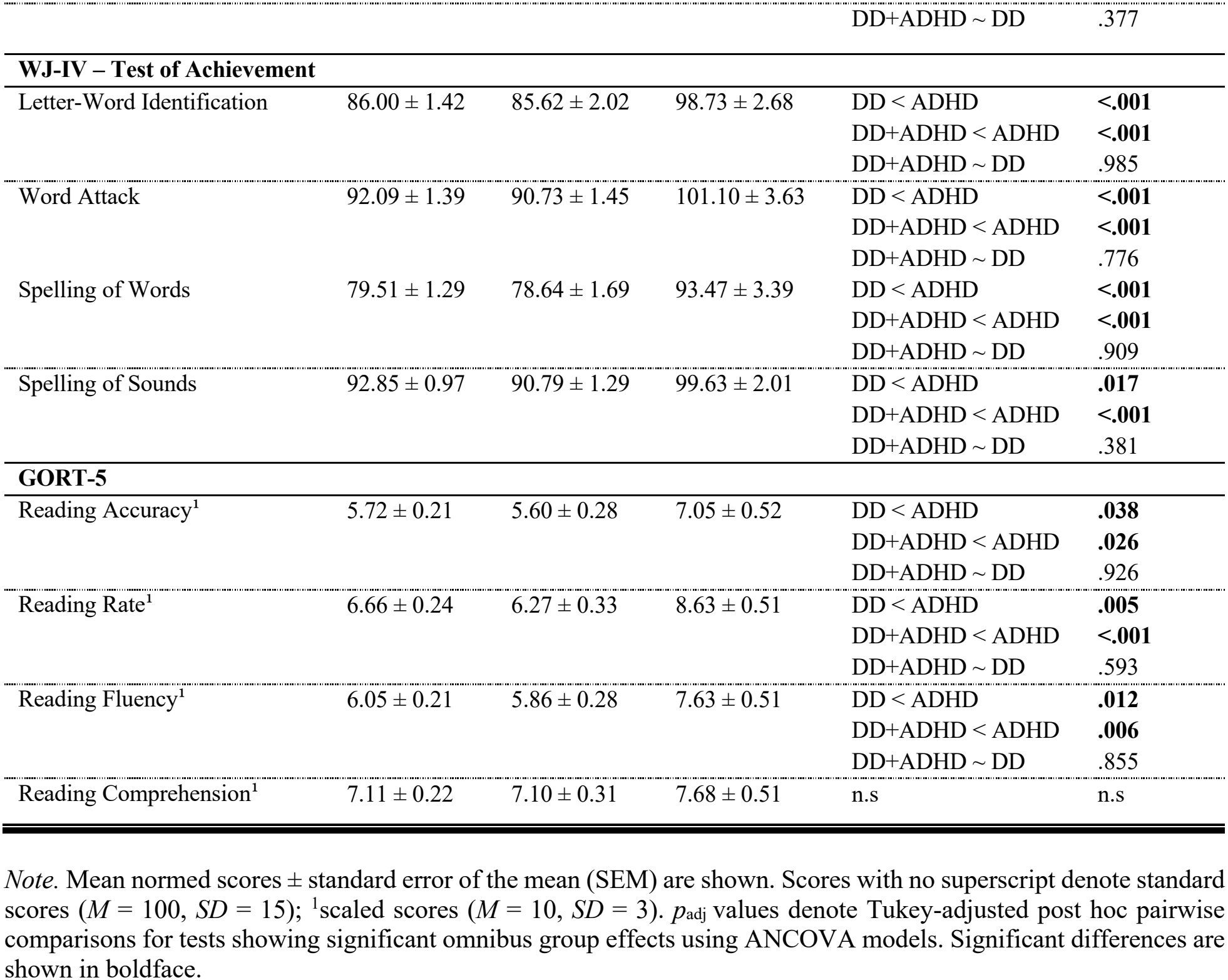
Reading and spelling scores per group and statistical model summaries.

| **Test scores** | **Groups** |  |  | **Post hoc pairwise comparisons** | ***p*<sub>adj</sub>** |
|  | **DD** | **DD+ADHD** | **ADHD** |  |  |
|  | *M* ± *SEM* | *M* ± *SEM* | *M* ± *SEM* |  |  |
|---|---|---|---|---|---|
| **TOWRE-II** |  |  |  |  |  |
| Sight Word Efficiency | 80.62 ± 1.46 | 80.89 ± 1.95 | 94.36 ± 4.36 | DD < ADHD | **<.001** |
|  |  |  |  | DD+ADHD < ADHD | **<.001** |
|  |  |  |  | DD+ADHD ~ DD | <.992 |
| Phonemic Decoding Efficiency | 81.08 ± 1.34 | 78.28 ± 1.64 | 93.84 ± 3.49 | DD < ADHD | **<.001** |
|  |  |  |  | DD+ADHD < ADHD | **<.001** |
|  |  |  |  | DD+ADHD ~ DD | .377 |
| **WJ-IV – Test of Achievement** |  |  |  |  |  |
| Letter-Word Identification | 86.00 ± 1.42 | 85.62 ± 2.02 | 98.73 ± 2.68 | DD < ADHD | **<.001** |
|  |  |  |  | DD+ADHD < ADHD | **<.001** |
|  |  |  |  | DD+ADHD ~ DD | .985 |
| Word Attack | 92.09 ± 1.39 | 90.73 ± 1.45 | 101.10 ± 3.63 | DD < ADHD | **<.001** |
|  |  |  |  | DD+ADHD < ADHD | **<.001** |
|  |  |  |  | DD+ADHD ~ DD | .776 |
| Spelling of Words | 79.51 ± 1.29 | 78.64 ± 1.69 | 93.47 ± 3.39 | DD < ADHD | **<.001** |
|  |  |  |  | DD+ADHD < ADHD | **<.001** |
|  |  |  |  | DD+ADHD ~ DD | .909 |
| Spelling of Sounds | 92.85 ± 0.97 | 90.79 ± 1.29 | 99.63 ± 2.01 | DD < ADHD | **.017** |
|  |  |  |  | DD+ADHD < ADHD | **<.001** |
|  |  |  |  | DD+ADHD ~ DD | .381 |
| **GORT-5** |  |  |  |  |  |
| Reading Accuracy<sup>1</sup> | 5.72 ± 0.21 | 5.60 ± 0.28 | 7.05 ± 0.52 | DD < ADHD | **.038** |
|  |  |  |  | DD+ADHD < ADHD | **.026** |
|  |  |  |  | DD+ADHD ~ DD | .926 |
| Reading Rate<sup>1</sup> | 6.66 ± 0.24 | 6.27 ± 0.33 | 8.63 ± 0.51 | DD < ADHD | **.005** |
|  |  |  |  | DD+ADHD < ADHD | **<.001** |
|  |  |  |  | DD+ADHD ~ DD | .593 |
| Reading Fluency<sup>1</sup> | 6.05 ± 0.21 | 5.86 ± 0.28 | 7.63 ± 0.51 | DD < ADHD | **.012** |
|  |  |  |  | DD+ADHD < ADHD | **.006** |
|  |  |  |  | DD+ADHD ~ DD | .855 |
| Reading Comprehension<sup>1</sup> | 7.11 ± 0.22 | 7.10 ± 0.31 | 7.68 ± 0.51 | n.s | n.s |

*Note.* Mean normed scores ± standard error of the mean (SEM) are shown. Scores with no superscript denote standard scores (*M* = 100, *SD* = 15); <sup>1</sup>scaled scores (*M* = 10, *SD* = 3). *p*<sub>adj</sub> values denote Tukey-adjusted post hoc pairwise comparisons for tests showing significant omnibus group effects using ANCOVA models. Significant differences are shown in boldface.

#### 3.2.2 BASC parent-report outcomes

Factorial ANCOVAs controlling for age and sex showed no significant DD × ADHD interactions or main effects of DD for any BASC composite score (Fig. 2, Table 3). Significant main effects of ADHD were observed for all BASC composite scores: Externalizing Problems, *F*(1, 201) = 78.58, *p* < .001; Internalizing Problems, *F*(1, 201) = 12.88, *p* < .001; Behavioral Symptoms Index, *F*(1, 201) = 92.32, *p* < .001; and Adaptive Skills, *F*(1, 201) = 59.34, *p* < .001. ADHD status was associated with higher Externalizing, Internalizing, and Behavioral Symptoms scores and lower Adaptive Skills scores. At the subscale level, Attention Problems showed a significant DD × ADHD interaction, *F*(1, 201) = 3.92, *p* = .049: both ADHD and DD+ADHD showed higher Attention Problems scores than the non-ADHD groups (both *p*_adj_ < .001), with ADHD also showing higher scores than DD+ADHD (*p*_adj_ = .027). TD and DD did not differ (*p*_adj_ = .586). No other DD × ADHD interactions were significant (see Table S1 for all BASC subscale results).

**Fig 2.**
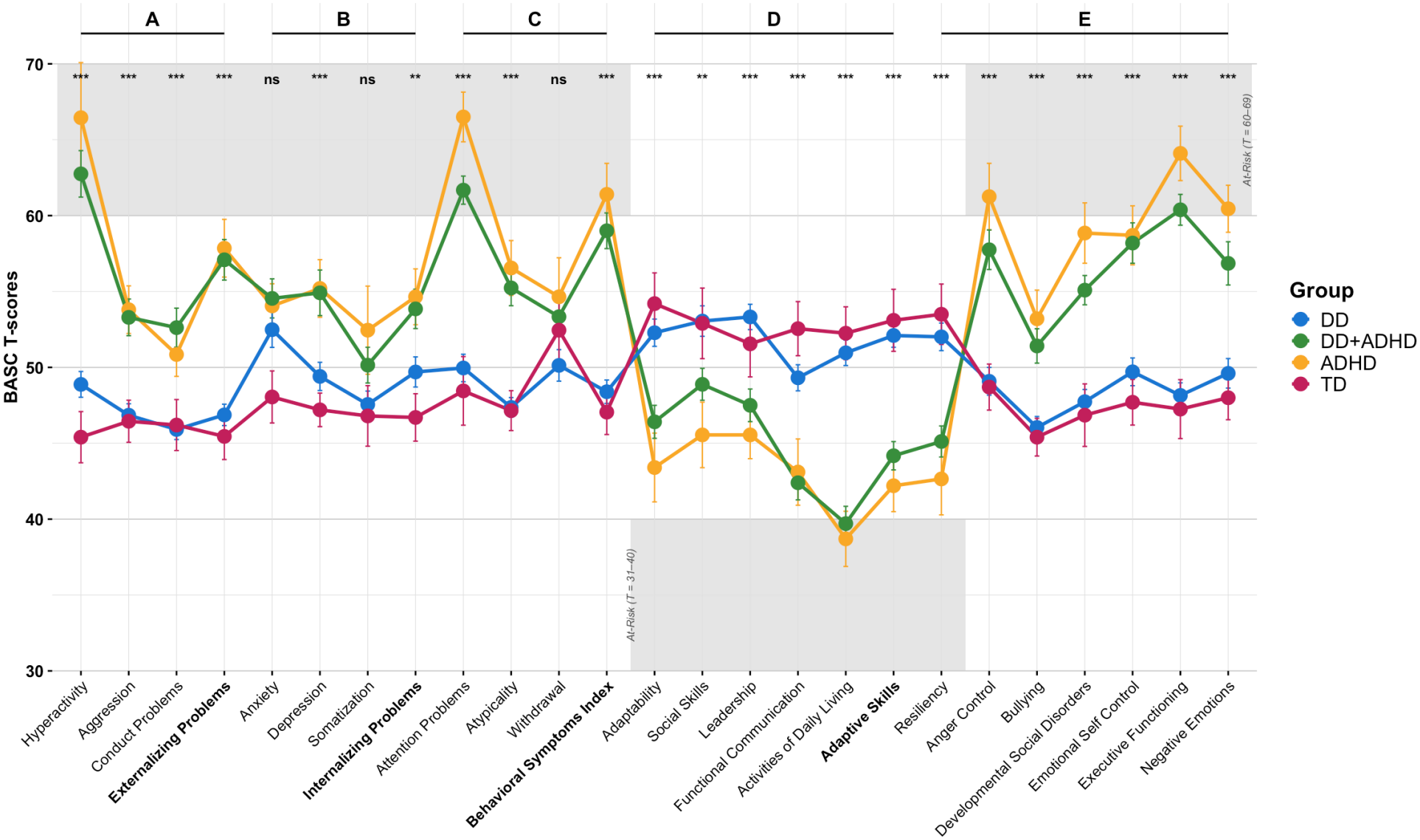
BASC composite and subscale scores per group. Mean normed scores ± standard errors of mean (*SEM*) are shown for each group. Bold labels denote composite scales; light gray labels denote subscales. For Panels A, B, C, and E, T-scores ≥ 60 reflect clinically at-risk or elevated difficulties. For Panel D and Resiliency subscale of Panel E, T-scores ≤ 40 reflect at-risk or elevated weaknesses. Asterisks indicate a significant main effect of ADHD (p ≤ .05 *, p ≤ .01 **, p ≤ .001 ***).

**Table 3.**
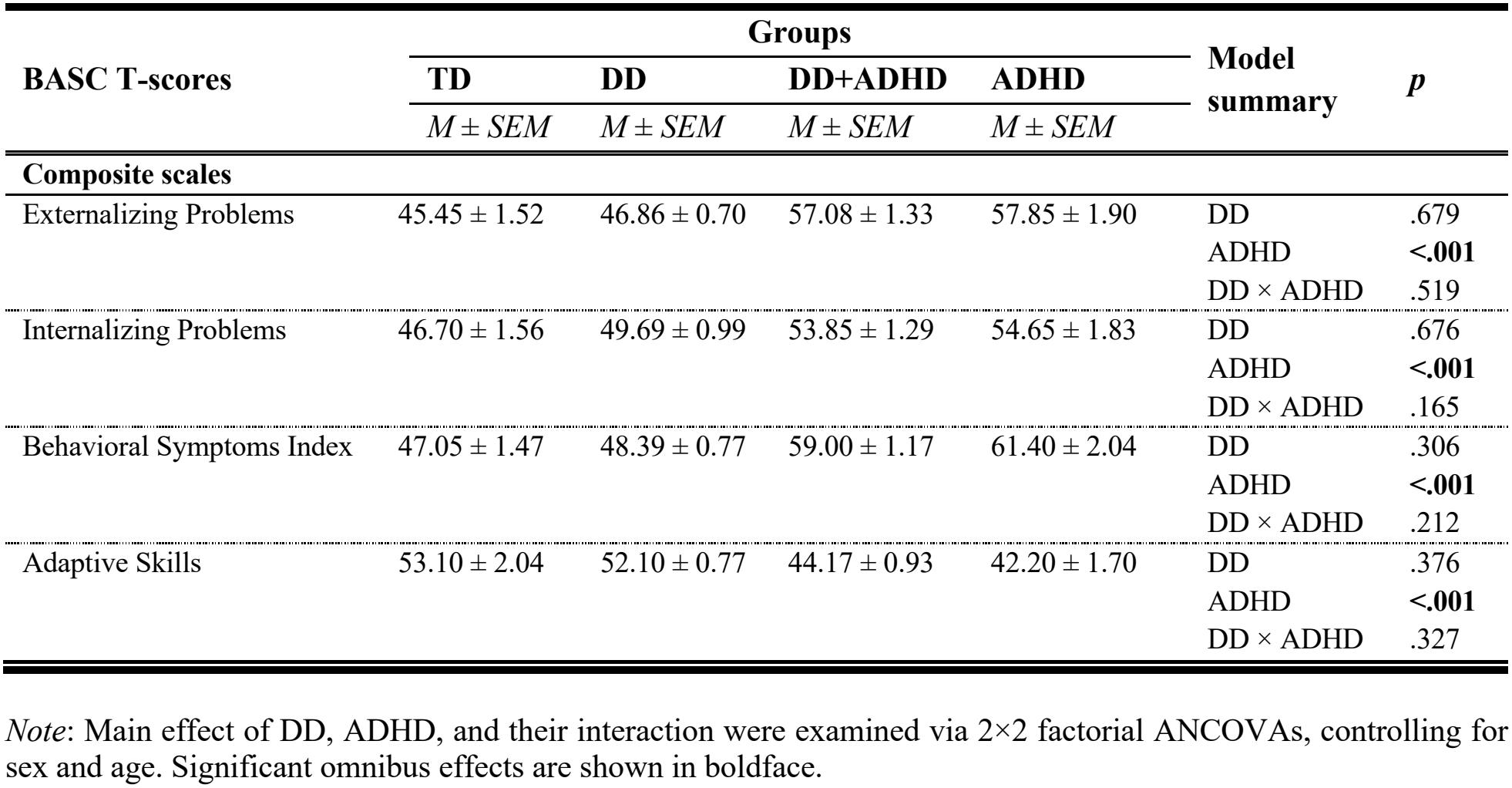
BASC composite scores per group and statistical model summaries.

| **BASC T-scores** | **Groups** |  |  |  | **Model summary** | ***p*** |
|  | **TD** | **DD** | **DD+ADHD** | **ADHD** |  |  |
|  | *M* ± *SEM* | *M* ± *SEM* | *M* ± *SEM* | *M* ± *SEM* |  |  |
|---|---|---|---|---|---|---|
| **Composite scales** |  |  |  |  |  |  |
| Externalizing Problems | 45.45 ± 1.52 | 46.86 ± 0.70 | 57.08 ± 1.33 | 57.85 ± 1.90 | DD | .679 |
|  |  |  |  |  | ADHD | **<.001** |
|  |  |  |  |  | DD × ADHD | .519 |
| Internalizing Problems | 46.70 ± 1.56 | 49.69 ± 0.99 | 53.85 ± 1.29 | 54.65 ± 1.83 | DD | .676 |
|  |  |  |  |  | ADHD | **<.001** |
|  |  |  |  |  | DD × ADHD | .165 |
| Behavioral Symptoms Index | 47.05 ± 1.47 | 48.39 ± 0.77 | 59.00 ± 1.17 | 61.40 ± 2.04 | DD | .306 |
|  |  |  |  |  | ADHD | **<.001** |
|  |  |  |  |  | DD × ADHD | .212 |
| Adaptive Skills | 53.10 ± 2.04 | 52.10 ± 0.77 | 44.17 ± 0.93 | 42.20 ± 1.70 | DD | .376 |
|  |  |  |  |  | ADHD | **<.001** |
|  |  |  |  |  | DD × ADHD | .327 |

*Note*: Main effect of DD, ADHD, and their interaction were examined via 2×2 factorial ANCOVAs, controlling for sex and age. Significant omnibus effects are shown in boldface.

Among participants with available Vanderbilt parent questionnaire reports, the inattentive presentation (available in *n* = 31) was most common in the DD+ADHD group, with 61% classified as inattentive (*n* = 19), 13% as hyperactive/impulsive (*n* = 4), and 26% as combined inattentive-hyperactive (*n* = 8). In the ADHD group (available in *n* = 17), 35% were classified as inattentive (*n* = 6), 12% as combined inattentive-hyperactive (*n* = 2), and none as hyperactive/impulsive; 52% (*n* = 9) did not meet criteria for a Vanderbilt-defined presentation. Thus, among participants meeting criteria for a specific presentation, inattentive symptomatology was most common in both ADHD groups.

### 3.3 Neuropsychological test results

Significant group differences were observed for Sound Awareness, *F*(2, 181) = 7.99, *p* < .001; Phonemic Fluency, *F*(2, 175) = 4.81, *p* = .009; and Nonword Repetition, *F*(2, 181) = 3.36, *p* = .036 (Fig. 3, Table 4). Across these measures, both DD and DD+ADHD groups had lower scores than the ADHD group and did not differ from one another. Significant group differences also emerged on two processing-speed measures: WISC-IV Symbol Search, *F*(2, 175) = 5.47, *p* = .004, and NEPSY-II Naming, *F*(2, 157) = 4.02, *p* = .019. On Symbol Search, the DD group outperformed both ADHD and DD+ADHD groups significantly. Moreover, the DD group performed significantly better than the DD+ADHD group on NEPSY Naming, whereas DD vs. ADHD group comparison was not significant. In the visuospatial domain, a significant group effect also emerged on ROCF 3-min Figure Recall, *F*(2, 175) = 3.85, *p* = .023; however, none of the post-hoc comparisons reached significance. Directionally, the DD group showed higher scores than the DD+ADHD and ADHD groups, which performed similar to one another. Statistical model summaries of all other non-significant test results are provided in Table S2.

**Fig 3.**
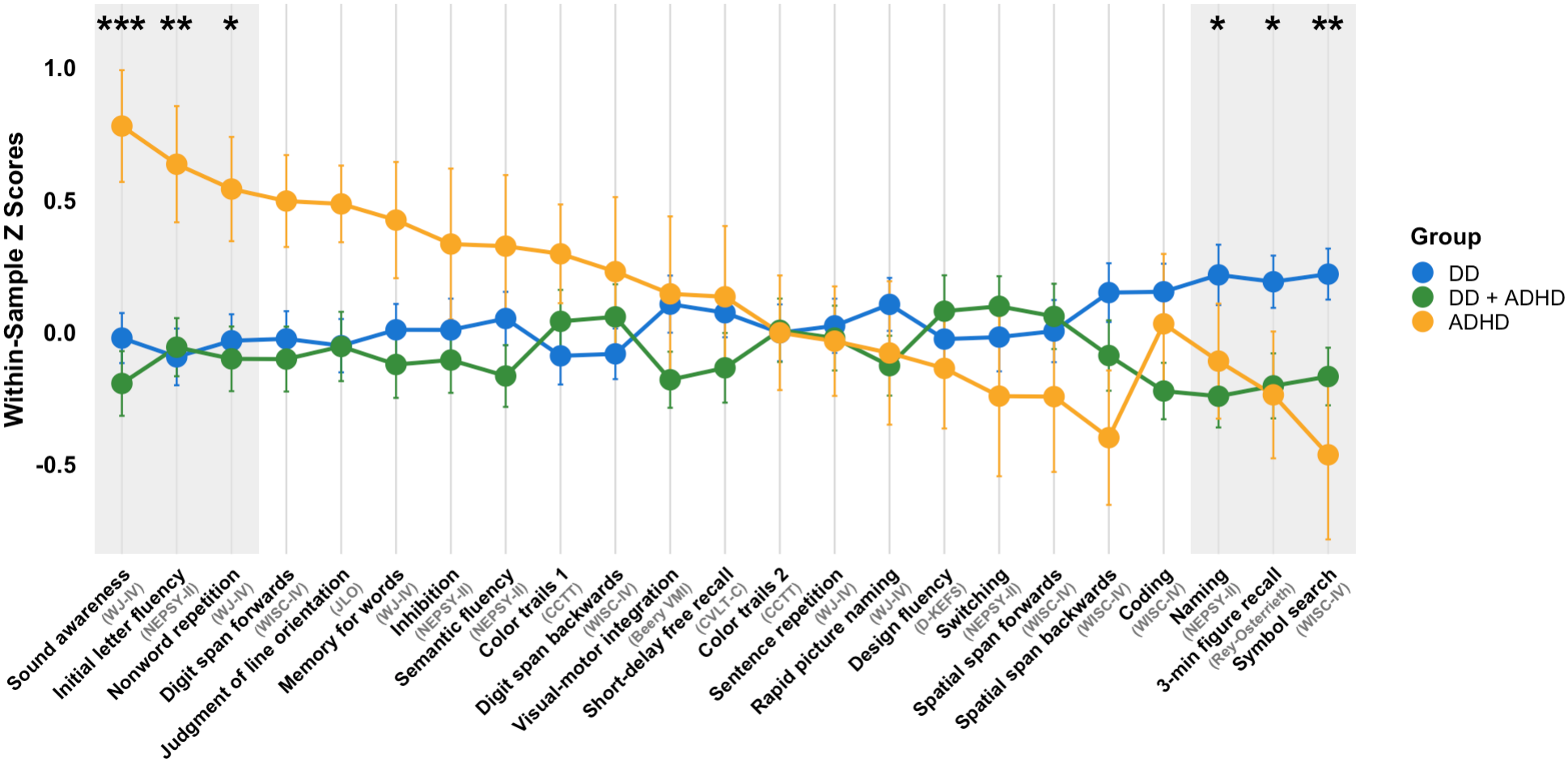
Group differences on neuropsychological test results. Mean scores ± standard error of mean (*SEM*) are shown for each group. Z-values reflect within-sample standardization of normed scores, for comparability across measures. Stars indicate the main effect of group (p ≤ 0.05 *, p ≤ 0.01 **, p ≤ 0.001 ***).

**Table 4.** Normed neuropsychological test results per group and statistical model summaries.

| **Tests** | **Groups** |  |  | **Post hoc pairwise comparisons** | ***p*<sub>adj</sub>** |
|  | **DD** | **DD+ADHD** | **ADHD** |  |  |
|  | *M ± SEM* | *M ± SEM* | *M ± SEM* |  |  |
|---|---|---|---|---|---|
| **Phonological Awareness** |  |  |  |  |  |
| WJ-IV Sound Awareness | 95.46 ± 1.32 | 93.07 ± 1.70 | 106.60 ± 2.94 | DD < ADHD<br>DD+ADHD < ADHD<br>DD+ADHD ~ DD | **.006**<br>**<.001**<br>.516 |
| **Short-term/Working Memory** |  |  |  |  |  |
| *Verbal* |  |  |  |  |  |
| WJ-IV Nonword Repetition | 99.14 ± 1.26 | 98.28 ± 1.54 | 106.37 ± 2.48 | DD < ADHD<br>DD+ADHD < ADHD<br>DD+ADHD ~ DD | **.035**<br>**.013**<br>.756 |
| WJ-IV Memory for Words | 95.00 ± 1.40 | 93.12 ± 1.81 | 100.94 ± 3.15 | -- | -- |
| WJ-IV Sentence Repetition | 96.75 ± 1.23 | 96.19 ± 1.47 | 96.05 ± 2.41 | -- | -- |
| WISC-IV Digit Span Forwards<sup>1</sup> | 8.62 ± 0.30 | 8.40 ± 0.35 | 10.11 ± 0.49 | -- | -- |
| WISC-IV Digit Span Backwards<sup>1</sup> | 8.46 ± 0.25 | 8.82 ± 0.32 | 9.26 ± 0.73 | -- | -- |
| *Visual* |  |  |  |  |  |
| WISC-IV Spatial Span Forwards<sup>1</sup> | 8.92 ± 0.31 | 9.07 ± 0.33 | 8.27 ± 0.75 | -- | -- |
| WISC-IV Spatial Span Backwards<sup>1</sup> | 10.14 ± 0.31 | 9.47 ± 0.37 | 8.60 ± 0.72 | -- | -- |
| **Episodic memory** |  |  |  |  |  |
| *Verbal* |  |  |  |  |  |
| CVLT-C Short Delay Free Recall<sup>4</sup> | 0.02 ± 0.09 | -0.18 ± 0.13 | 0.08 ± 0.25 | -- | -- |
| *Visual* |  |  |  |  |  |
| 3-min Figure Recall<sup>3</sup> | 46.17 ± 1.15 | 41.61 ± 1.42 | 41.21 ± 2.78 | ADHD ~ DD<br>DD+ADHD ~ ADHD<br>DD+ADHD ~ DD | .126<br>.861<br>.067 |
| **Processing Speed** |  |  |  |  |  |
| *Verbal* |  |  |  |  |  |
| WJ-IV Rapid Picture Naming | 92.31 ± 1.15 | 89.65 ± 1.30 | 90.20 ± 3.12 | -- | -- |
| *Visual* |  |  |  |  |  |
| NEPSY-II (Naming)<sup>1</sup> | 8.04 ± 0.36 | 6.58 ± 0.38 | 7.00 ± 0.69 | DD ~ ADHD<br>DD+ADHD ~ ADHD<br>DD+ADHD < DD | .494<br>.799<br>**.013** |
| WISC-IV Symbol Search<sup>1</sup> | 10.00 ± 0.26 | 8.96 ± 0.29 | 8.16 ± 0.86 | ADHD < DD<br>DD+ADHD ~ ADHD<br>DD+ADHD < DD | **.022**<br>.474<br>**.050** |
| WISC-IV Coding<sup>1</sup> | 8.03 ± 0.30 | 6.96 ± 0.31 | 7.68 ± 0.76 | -- | -- |
| Children’s Color Trails 1 | 90.38 ± 1.97 | 92.76 ± 2.16 | 97.40 ± 3.39 | -- | -- |
| **Generativity** |  |  |  |  |  |
| *Verbal* |  |  |  |  |  |
| NEPSY-II Initial Letter Fluency<sup>1</sup> | 8.44 ± 0.32 | 8.55 ± 0.33 | 10.65 ± 0.67 | DD < ADHD<br>DD+ADHD < ADHD<br>DD+ADHD ~ DD | **.006**<br>**.020**<br>.883 |
| NEPSY-II Semantic Fluency<sup>2</sup> | 38.08 ± 0.89 | 36.16 ± 1.04 | 40.50 ± 2.38 | -- | -- |
| *Visual* |  |  |  |  |  |
| D-KEFS Design Fluency<sup>1</sup> | 10.78 ± 0.28 | 11.05 ± 0.35 | 10.50 ± 0.58 | -- | -- |
| **Cognitive Inhibition** |  |  |  |  |  |
| NEPSY-II (Inhibition)<sup>1</sup> | 7.86 ± 0.37 | 7.50 ± 0.33 | 8.88 ± 0.90 | -- | -- |
| **Cognitive Flexibility** |  |  |  |  |  |
| NEPSY-II (Switching)<sup>1</sup> | 8.87 ± 0.39 | 9.22 ± 0.35 | 8.19 ± 0.92 | -- | -- |
| Children’s Color Trails 2 | 86.55 ± 1.72 | 86.70 ± 1.92 | 86.55 ± 3.47 | -- | -- |
| **Visuospatial Functioning** |  |  |  |  |  |
| Judgment of Line Orientation<sup>4</sup> | -0.46 ± 0.13 | -0.47 ± 0.17 | 0.24 ± 0.19 | -- | -- |
| Beery Visual-Motor Integration | 93.44 ± 1.24 | 90.15 ± 1.22 | 93.89 ± 3.37 | -- | -- |

*Note.* Scores are reported as follows: No superscript: Standard scores (*M* = 100, *SD* = 15); <sup>1</sup>Scaled scores (*M* = 10, *SD* = 3); <sup>2</sup>Raw scores due to poor interrater reliability (i.e., judgments about whether successive responses reflected the same vs. different semantic category). <sup>3</sup> T-scores (*M* = 50, *SD* = 10). <sup>4</sup>Z-scores (*M* = 0, *SD* = 1). Group differences were examined with ANCOVAs, with Tukey’s post hoc comparisons shown when group effects reached significance. Significant differences are shown in boldface.

### 3.4 Imaging results

#### 3.4.1 Global brain metrics

There were no significant DD × ADHD interactions or main effects of DD or ADHD on eTIV or mean in-scanner motion (all *p*s > .05; Table 5). In contrast, global FA showed significant main effect of ADHD, *F*(1, 193) = 14.91, *p* < .001, with lower global FA in participants with ADHD than those without ADHD, controlling for age, sex, eTIV, and in-scanner motion. There was no significant main effect of DD or DD × ADHD interaction (*p*s > .183).

**Table 5.** Global brain volumetrics and in-scanner motion per group.

|  | **TD** | **DD** | **DD+ADHD** | **ADHD** |
|---|---|---|---|---|
| Estimated Total Intracranial Volume (eTIV) | 1097 ± 20.9 | 1079 ± 10.9 | 1082 ± 13.7 | 1079 ± 19.5 |
| In-scanner motion | 0.54 ± 0.06 | 0.58 ± 0.02 | 0.60 ± 0.03 | 0.68 ± 0.07 |
| Global Fractional Anisotropy (gFA) | 0.41 ± 0.002 | 0.40 ± 0.001 | 0.39 ± 0.002 | 0.39 ± 0.004 |

*Note*: estimated Total Intracranial Volume (eTIV) and global fractional anisotropy (FA) are presented as means ± standard error of mean (*SEM*). eTIV is in cubic centimeters (mm<sup>3</sup>/1000).

#### 3.4.2 White matter results

Significant DD × ADHD interactions were observed in six tracts following FDR correction (Fig. 4; Table 6): the left arcuate fasciculus (AF), *F*(1, 191) = 6.80, *p*_FDR_ = .039; left frontal aslant tract (FAT), *F*(1, 192) = 8.81, *p*_FDR_ = .034; left inferior fronto-occipital fasciculus (IFOF), *F*(1, 191) = 6.50, *p*_FDR_ = .039; right inferior longitudinal fasciculus (ILF), *F*(1, 192) = 7.00, *p*_FDR_ = .039; left frontostriatal tract, *F*(1, 192) = 7.42, *p*_FDR_ = .039; and right frontostriatal tract, *F*(1, 192) = 10.37, *p*_FDR_ = .039 (Fig. 4A–F).

**Fig 4.**
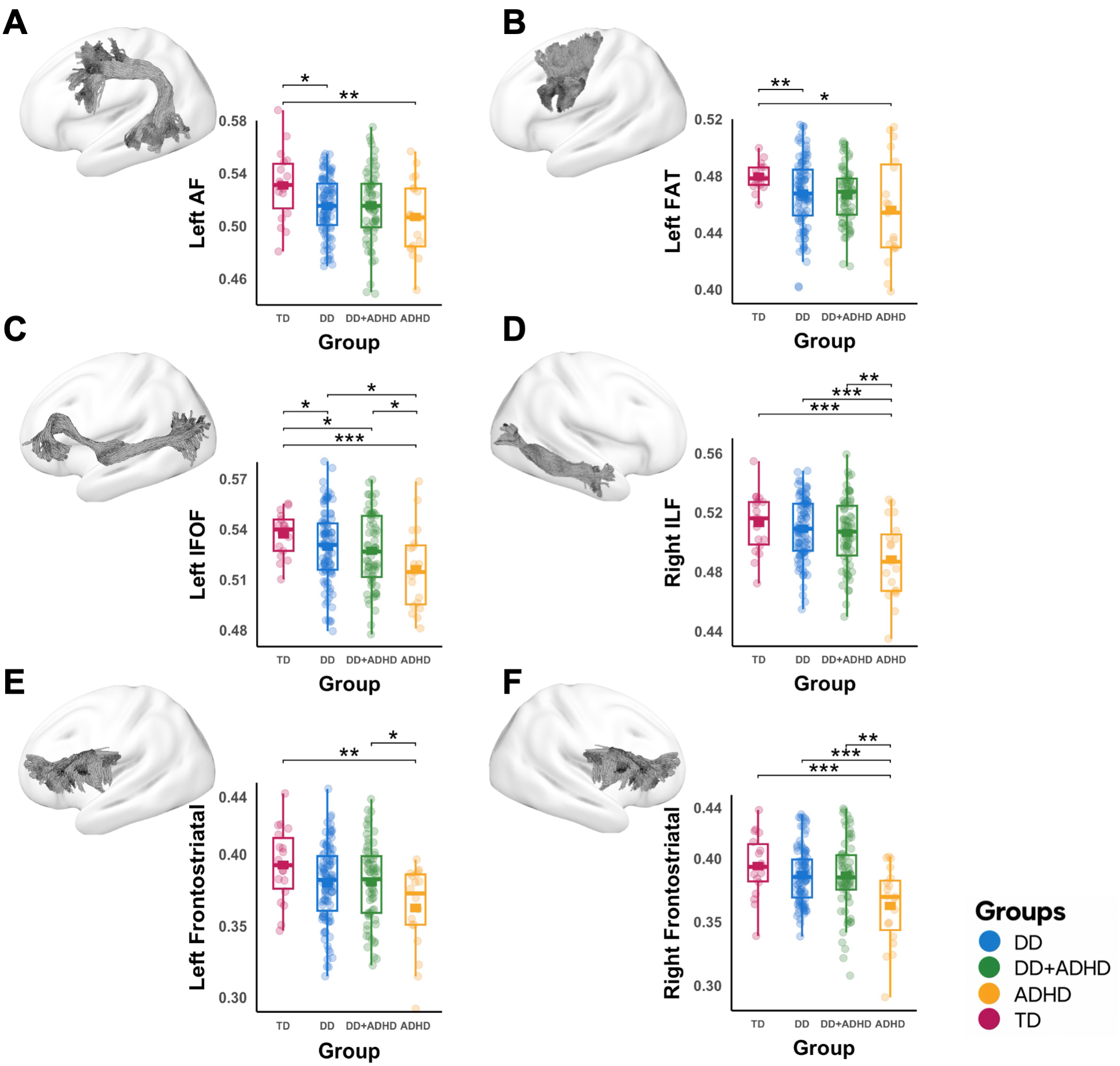
Significant DD × ADHD interaction effects on fractional anisotropy in six pathways. Boxplots show the median and interquartile range; whiskers represent 1.5 × the interquartile range. Thicker lines inside boxes indicate the means. Asterisks denote Holm-adjusted post hoc pairwise group comparisons in cases of significant interaction (*p* ≤ 0.05 *, *p* ≤ 0.01 **, *p* ≤ 0.001 ***).

**Table 6.** Statistical model summaries for mean FA in WM pathways showing significant post-FDR DD × ADHD interactions.

| **Tract** | ***p*<sub>FDR</sub>** | **Post hoc pairwise comparisons** | **Estimate** | ***p*<sub>adj</sub>** |
|---|---|---|---|---|
| **A. Left Arcuate Fasciculus (AF)** |  |  |  |  |
| DD × ADHD | **.039** | ADHD < TD | 0.023 | **.006** |
|  |  | DD ~ DD+ADHD | -- | .794 |
|  |  | DD < TD | 0.015 | **.020** |
|  |  | ADHD ~ DD+ADHD | -- | .172 |
|  |  | DD ~ ADHD | -- | .213 |
|  |  | DD+ADHD ~ TD | -- | .080 |
| **B. Left Frontal Aslant Tract (FAT)** |  |  |  |  |
| DD × ADHD | **.034** | ADHD < TD | 0.02 | **.011** |
|  |  | DD ~ DD+ADHD | -- | .872 |
|  |  | DD < TD | 0.01 | **.002** |
|  |  | ADHD ~ DD+ADHD | -- | .193 |
|  |  | DD ~ ADHD | -- | .175 |
|  |  | DD+ADHD < TD | -- | .067 |
| **C. Left Inferior Fronto-occipital Fasciculus (IFOF)** |  |  |  |  |
| DD × ADHD | **.039** | ADHD < TD | 0.02 | **<.001** |
|  |  | DD ~ DD+ADHD | -- | .489 |
|  |  | DD < TD | 0.008 | **.031** |
|  |  | ADHD < DD+ADHD | 0.01 | **.050** |
|  |  | ADHD < DD | 0.01 | **.025** |
|  |  | DD+ADHD < TD | 0.01 | .**025** |
| **D. Right Inferior Longitudinal Fasciculus (ILF)** |  |  |  |  |
| DD × ADHD | **.039** | ADHD < TD | 0.02 | **.001** |
|  |  | DD ~ DD+ADHD | -- | .435 |
|  |  | DD ~ TD | -- | .404 |
|  |  | ADHD < DD+ADHD | 0.01 | **.004** |
|  |  | ADHD < DD | 0.01 | **.001** |
|  |  | DD+ADHD ~ TD | -- | .210 |
| **E. Left Frontostriatal tract** |  |  |  |  |
| DD × ADHD | **.039** | ADHD < TD | 0.02 | **.007** |
|  |  | DD ~ DD+ADHD | -- | .583 |
|  |  | DD ~ TD | -- | .130 |
|  |  | ADHD < DD+ADHD | 0.01 | **.021** |
|  |  | ADHD ~ DD | -- | .082 |
|  |  | DD+ADHD ~ TD | -- | .264 |
| **F. Right Frontostriatal tract** |  |  |  |  |
| DD × ADHD | **.039** | ADHD < TD | 0.02 | **.001** |
|  |  | DD ~ DD+ADHD | -- | .863 |
|  |  | DD ~ TD | -- | .363 |
|  |  | ADHD < DD+ADHD | 0.02 | **<.001** |
|  |  | ADHD < DD | 0.02 | **.001** |
|  |  | DD+ADHD ~ TD | -- | .444 |

*Note*. DD = developmental dyslexia; ADHD = attention-deficit/hyperactivity disorder; TD = typically developing. *p*<sub>FDR</sub> values are false discovery rate-corrected across tracts. Holm-corrected post-hoc pairwise comparisons are reported only for tracts showing a significant DD × ADHD interaction. Estimates represent adjusted mean differences between the groups. All models included age, sex, eTIV, and in-scanner motion as covariates.

Holm-corrected follow-up contrasts revealed several patterns. In the left AF and FAT, DD+ADHD did not differ significantly from either single-diagnosis group or TD, whereas both DD and ADHD showed significantly lower FA than TD (Fig. 4A–B). In three tracts (left IFOF, right ILF, and right frontostriatal tract) DD and DD+ADHD did not differ significantly from one another, whereas ADHD showed significantly lower FA than both groups and TD (Fig. 4C–D, F). In the left IFOF, both DD and DD+ADHD additionally showed significantly lower FA than TD. Finally, in the left frontostriatal tract, ADHD again showed significantly lower FA than DD+ADHD and TD, whereas DD, DD+ADHD, and TD did not differ significantly from one another (Fig. 4E).

In sum, DD and DD+ADHD did not differ significantly from one another in any of these six tracts, whereas ADHD was more consistently characterized by lower FA relative to the other groups. Across three left-hemisphere tracts (AF, FAT, IFOF), the DD group showed significantly lower FA than TD, with this difference also extending to DD+ADHD in the left IFOF.

No significant main effects of DD status were observed after FDR correction. In contrast, significant main effects of ADHD status were observed in three right hemisphere tracts (Fig. 5): SLF, *F*(1, 191) = 11.24, *p*_FDR_ = .007, AF, *F*(1, 191) = 6.88, *p*_FDR_ = .039, and IFOF, *F*(1, 190) = 6.34, *p*_FDR_ = .030. Across these tracts, FA was significantly lower in participants with ADHD than in those without ADHD. No other significant main or interaction effects were observed in the remaining tracts (see Table S3).

**Fig 5.**
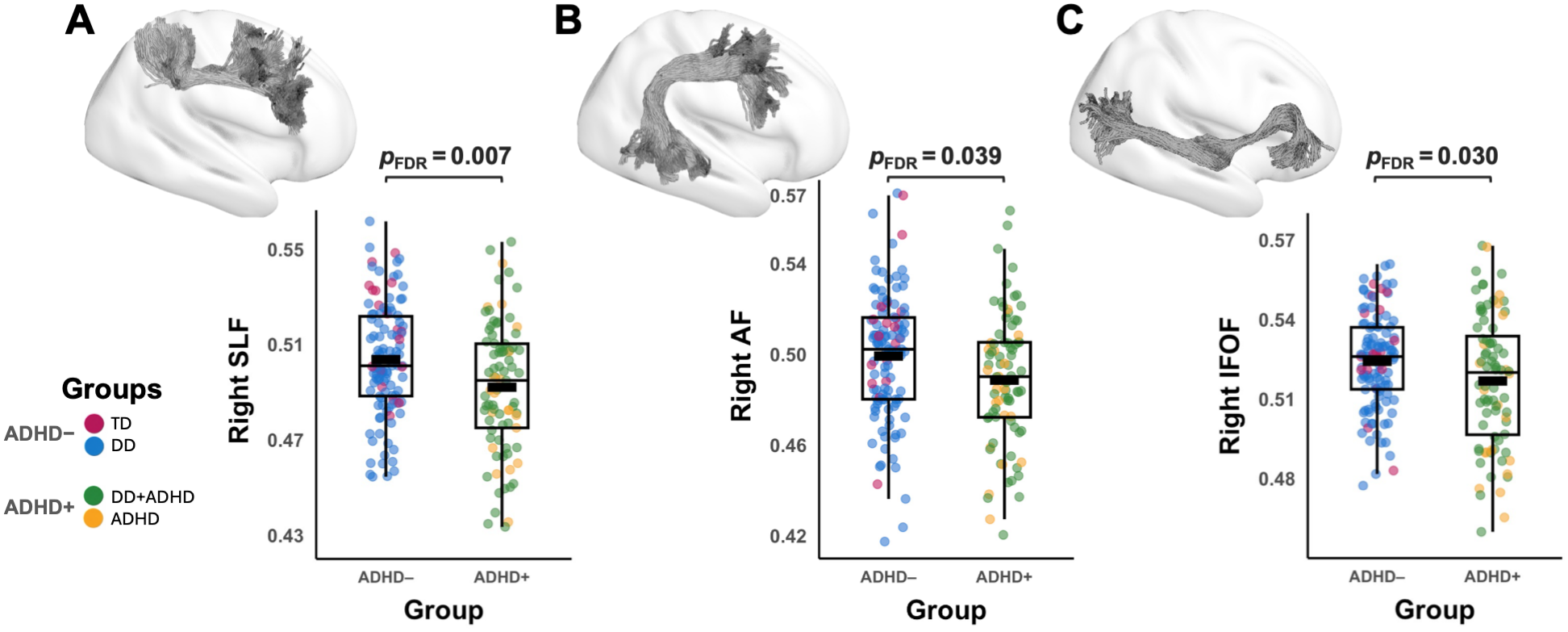
Main effect of ADHD indicating lower fractional anisotropy in ADHD+ than ADHD− groups. Boxplots show the median and interquartile range; whiskers represent 1.5 × the interquartile range. Thicker lines inside boxes indicate the means.

Follow-up analyses of MD, AD, and RD provided additional insight into the diffusion profiles underlying the FA findings. Significant DD × ADHD interactions in RD were observed in the left AF, left IFOF, right ILF, and left frontostriatal tract (Fig. S1, Table S4). Follow-up pairwise comparisons showed significantly higher RD in the ADHD group than in the TD group across all four tracts. In the right ILF, the ADHD group also exhibited significantly higher RD than the DD and DD+ADHD groups, whereas in the left frontostriatal tract, RD was significantly higher in the ADHD group than in the DD+ADHD and TD groups. A significant main effect of ADHD status on RD was also observed in the right IFOF, with higher RD in participants with ADHD than in those without ADHD (Fig. S2, Table S5). The main effect of ADHD status on RD in the right AF was marginally significant and showed the same pattern, with higher RD in participants with ADHD than in those without ADHD. No other analyses of MD, AD, or RD revealed significant main effects of DD or ADHD status or significant DD × ADHD interactions.

## 4. DISCUSSION

We combined extensive neuropsychological assessment with diffusion MRI to characterize the cognitive and neuroanatomical profile of co-occurring developmental dyslexia and ADHD (DD+ADHD) in children and adolescents. Three main findings emerged. First, co-occurring ADHD was not associated with greater reading or spelling difficulties in children with DD. Second, DD+ADHD combined cognitive features observed in the single-condition groups, with DD-related phonological difficulties alongside ADHD-related weaknesses in speeded visual processing. Third, white matter findings did not support a simple additive account of DD+ADHD. Instead, ADHD status was associated with a predominantly right-lateralized pattern of lower fractional anisotropy (FA) in pathways implicated in attentional and visuospatial processing.

### 4.1 Co-occurring ADHD was not associated with greater reading difficulties in DD

Reading and spelling performance did not differ significantly between the DD and DD+ADHD groups, providing no evidence that co-occurring ADHD was associated with greater literacy difficulties in children with DD. This finding is consistent with previous studies reporting comparable reading performance in DD and DD+ADHD (Al Dahhan et al., 2022; Horowitz-Kraus et al., 2019; Langer et al., 2019; Marks et al., 2026; Rosch et al., 2025). As expected from their diagnostic classification, both DD groups performed more poorly than the ADHD group across most word-level reading and spelling measures. Despite stronger word-level literacy skills in ADHD, reading comprehension was relatively weak and did not differ significantly across the three clinical groups. This aligns with evidence of comprehension difficulties in ADHD (Miller et al., 2013; Parks et al., 2022; Plourde et al., 2015), even after accounting for parental education, nonverbal IQ, and vocabulary (Marks et al., 2026). Such difficulties may partly reflect the demands of sustaining attention, suppressing irrelevant information, and integrating ideas across text (Parks et al., 2022).

Among participants with available Vanderbilt questionnaires, the predominantly inattentive presentation was most common in both the ADHD and DD+ADHD groups. This distribution aligns with population-based evidence that predominantly inattentive ADHD is the most common presentation (Willcutt, 2012) and may help contextualize the ADHD group’s weaker comprehension despite stronger word-level literacy skills. Interpretation of this pattern should also consider our recruitment strategy, as 14 of 20 participants with ADHD without DD (70%) were recruited from specialized partner schools serving children with language- and learning-based difficulties. This recruitment may have enriched our sample for academic difficulties, and therefore warrants caution when generalizing the reading comprehension findings to the broader population of children with ADHD.

### 4.2 Distinct cognitive profiles in DD and ADHD

All children with DD, regardless of ADHD status, showed similar difficulties on tasks that rely heavily on phonological processing. This pattern is consistent with the well-established role of phonological difficulties in DD (Lyon et al., 2003; Pennington & Lefly, 2001; Scarborough, 1998; Snowling, 2000). Difficulties were evident not only in Sound Awareness but also in Nonword Repetition and Phonemic Fluency, with the latter drawing heavily on verbal executive functions, including lexical retrieval, working memory, and executive control. Phonemic Fluency is particularly interesting because it requires rapid lexical search according to a phonemic constraint while monitoring responses and inhibiting repetitions or irrelevant words (Amunts et al., 2020; Hurks et al., 2006; Shao et al., 2014). Yet, despite the known executive difficulties associated with ADHD (Kofler et al., 2024), both DD groups showed lower phonemic fluency than the ADHD group. These findings suggest that children with DD may have difficulty with the executive manipulation of phonological information, regardless of ADHD status, consistent with prior evidence of reduced phonemic, but not semantic or nonverbal fluency in DD (Smith-Spark et al., 2017). In fact, recent evidence suggests that semantic fluency may represent a relative strength in some children with DD (Lukic et al., 2025), indicating that retrieval of semantically mediated lexical information may be relatively spared.

As most children with DD in the present study had reading difficulties persistent enough to warrant enrollment in specialized schools, further studies are required to determine whether this verbal executive/phonological profile represents a phenotype of persistent DD (e.g., Pinheiro-Chagas et al., 2026) that could be identified early and targeted through intervention. Consistent with the possibility of alternative compensatory mechanisms, Hoeft et al. (2011) found that greater right inferior frontal activation and stronger right SLF/AF white matter organization predicted subsequent reading improvement in children with persistent DD. Thus, if impaired cognitive control over phonological information contributes to persistent DD, interventions that specifically strengthen the efficient retrieval and manipulation of phonological representations may facilitate compensation, potentially accompanied by greater engagement of right frontal dorsal pathways.

Contrary to our prediction, we found no significant group differences in inhibition or cognitive flexibility. Instead, the clearest ADHD-associated difference emerged in speeded visual processing: both ADHD groups performed more poorly than DD on Symbol Search and did not differ significantly from one another. Symbol Search requires rapid visual scanning and discrimination under time pressure and therefore places demand on the efficient allocation of attention to visually presented information. Prior work has identified weaknesses in perceptual processing speed and visual search in ADHD, with less efficient performance on tasks with a higher perceptual load associated with inattentive symptoms (Kibby et al., 2019). Notably, a study directly comparing individuals with learning difficulties, ADHD symptoms, and their co-occurrence similarly found poorer Symbol Search performance in the ADHD and co-occurring groups relative to the non-ADHD group (Bernaudo & Pellegrino, 2023). Together, these findings suggest that reduced efficiency in speeded visual processing may represent an ADHD-related cognitive feature that affects children when ADHD co-occurs with DD.

Additional measures provided more tentative evidence of broader visual processing and memory weaknesses. Significant omnibus effects emerged for NEPSY-II Naming and Rey-Osterrieth Complex Figure 3-min Recall, with average performance in DD and low-average performance in both ADHD groups. However, DD+ADHD differed significantly from DD only on Naming; corresponding differences in Figure Recall and Spatial Span Backwards did not reach significance. Although these tasks engage distinct processes, their shared visual demands suggest a possible additional vulnerability in DD+ADHD. Ramamurthy et al. (2026) similarly identified reading difficulties in children with relatively strong phonological and language skills but weak rapid visual processing, while stronger visual processing appeared potentially compensatory in children with weaker language skills. Although ADHD was not characterized in that study, these findings highlight visual processing as a potential contributor to reading difficulties beyond phonology. Future studies should test whether interventions supporting visual-attentional efficiency improve reading efficiency and comprehension in children with ADHD, with or without DD.

### 4.3 White matter patterns associated with DD × ADHD interactions

Within tracts showing significant DD × ADHD interactions, DD showed lower FA than TD in three left-hemisphere pathways: the arcuate fasciculus (AF), frontal aslant tract (FAT), and inferior fronto-occipital fasciculus (IFOF). These contrasts align with prior evidence implicating left-hemisphere language and reading pathways in DD but should not be interpreted as a general main effect of DD, which was not significant in our factorial analyses. The left AF has been linked to phonological awareness, phonological memory, and reading development (Saygin et al., 2013; Su et al., 2018; Van Der Auwera et al., 2017; Vandermosten et al., 2012; Vavassori et al., 2023). The left FAT connects the inferior frontal gyrus (IFG) with pre-SMA/SMA and supports speech and language production, particularly volitional word retrieval and fluency (Dick et al., 2019; Tremblay & Dick, 2016), consistent with evidence linking this frontal network to fluency across tumor, stroke, and neurodegenerative studies (Catani et al., 2013; Kinoshita et al., 2015; Mandelli et al., 2014). The left IFOF is a ventral reading pathway associated with orthographic processing and reading ability (Van Der Auwera et al., 2017; Vandermosten et al., 2012; Zhao et al., 2016).

These pairwise differences were not uniformly observed in DD+ADHD: only the left IFOF showed significantly lower FA than TD in both DD groups. However, DD and DD+ADHD did not differ significantly in any of the six interaction tracts, and ADHD showed the lowest FA in several pathways. Thus, we found no evidence that co-occurring ADHD altered DD-associated white matter differences. Rather, group differences varied with both DD and ADHD status, consistent with a non-additive relationship.

The remaining interaction patterns primarily reflected lower FA in ADHD relative to DD+ADHD and other comparison groups, particularly in the left IFOF, right ILF, and frontostriatal tracts. This pattern likewise argues against a simple additive account in which DD+ADHD would show combined or more pronounced differences than either condition alone. One possible contributor to this pattern is variation in ADHD symptom severity: children in the ADHD group showed, on average, higher parent-reported Attention Problems scores than children with DD+ADHD. More broadly, the findings raise the possibility that the neurodevelopmental correlates of ADHD symptoms may differ depending on whether they occur alone or in the context of DD. This interpretation remains tentative, however, given the relatively small ADHD group and the recruitment characteristics of the present sample.

Follow-up analyses of diffusivity measures provided additional insight into these FA differences. In several of the pathways showing FA interactions, lower FA in the ADHD group was accompanied by higher radial diffusivity (RD), without corresponding differences in axial diffusivity (AD), suggesting that greater diffusion perpendicular to the principal tensor orientation contributed to the reduced anisotropy. Similar combinations of lower FA and elevated RD have been reported previously in children with ADHD and reading difficulties (Christodoulou et al., 2017; Nagel et al., 2011; Vandermosten et al., 2012). Although elevated RD has been associated with altered myelination in experimental models, it is also influenced by fiber organization, packing, and crossing fibers, making it difficult to infer the biological mechanisms driving this observation (Jones et al., 2013; Song et al., 2002; Wheeler-Kingshott & Cercignani, 2009). Overall, these findings point to a relatively consistent radial diffusion profile underlying the lower FA findings.

### 4.4 White matter differences associated with ADHD status

ADHD status was associated with lower FA in a predominantly right hemisphere pattern involving the SLF, AF, and IFOF. In contrast to the interaction effects described above, these main effects indicate lower FA in participants with ADHD across DD status. This right-lateralized pattern is notable given the established role of right hemisphere fronto-temporo-parietal systems in visuospatial attention, spatial orienting, and attentional control (Thiebaut de Schotten et al., 2011). The right SLF, for example, has been implicated in visuospatial attention and executive control, whereas left SLF subdivisions are more strongly associated with speech and language processing (Maldonado et al., 2012; Wang et al., 2016). Similarly, the right IFOF has been proposed to support the integration and selection of visually relevant information for goal-directed behaviour (Conner et al., 2018). Although direct brain-behavior associations were not tested here, this predominantly right-lateralized white matter pattern is broadly consistent with the weaknesses in speeded visual processing observed in participants with ADHD, particularly on Symbol Search.

Our right SLF findings also converge with prior evidence implicating this pathway in co-occurring reading and attentional difficulties. Slaby and colleagues (2023) reported reduced FA in the SLF in children with DD+ADHD relative to TD, with the DD group showing intermediate values, and proposed the SLF as a potential point of convergence between reading and attentional control networks. In the present study, however, lower right SLF FA was associated with ADHD status across DD status rather than being specific to the DD+ADHD group. Taken together, these findings suggest that the right SLF microstructure may be particularly relevant to attentional and visually mediated cognitive processes in children with ADHD, including when ADHD co-occurs with DD. Direct examination of associations between white matter microstructure and visual-attentional performance will be important for testing this possibility.

### 4.5 Clinical implications

Our findings have practical implications for clinicians and educators because they suggest that children with DD and/or ADHD may present as struggling readers for different underlying reasons that require different remediation options. In ADHD, reading comprehension difficulties might be more closely tied to attentional control, visual executive, and classroom demands, making supports for sustained engagement with text crucial. For children with DD+ADHD, the combination of DD-related phonological difficulties and ADHD-related weaknesses in speeded visual processing suggest that visual-attentional processes may represent additional targets for intervention beyond traditional phonics-based reading instruction. This possibility is supported by longitudinal evidence that visuospatial attention contributes to subsequent reading development and by intervention studies showing that training attentional processes can improve reading performance in children with dyslexia (Facoetti et al., 2003; Franceschini et al., 2012, 2013, 2017). Although such approaches have not been specifically evaluated in children with co-occurring DD and ADHD, our findings provide a rationale for investigating whether visual-attention training could complement standard reading intervention in this group.

In persistent DD and DD co-occurring with ADHD, by contrast, phonics training on its own may not be sufficient, and a more integrated approach that also addresses verbal executive difficulties may be needed (e.g., Horowitz-Kraus et al., 2019; Langer et al., 2019; Tamm et al., 2017). Intervention may also benefit from targeting oral language skills beyond phonology and sound awareness, including morphological awareness. Evidence in children with dyslexia indicates that morphology-focused instruction can produce gains in decoding and spelling comparable to phonology-focused instruction while providing additional benefits for vocabulary (Wang-Kildegaard et al., 2026). These findings further support moving beyond a one-size-fits-all approach toward interventions tailored to the specific cognitive and linguistic profile of the child. This is particularly important given evidence that children with DD+ADHD may face compounded academic disadvantage due to lowered expectations (Rodrigo et al., 2024).

### 4.6 Limitations and future directions

Several limitations warrant consideration. First, participants were recruited primarily from specialized schools providing intensive support for reading and language-based learning difficulties, potentially limiting generalizability to more socioeconomically and educationally diverse DD populations. Routine reading intervention may also have attenuated DD-related neuropsychological differences through remediation or compensation. Nevertheless, substantial reading difficulties persisted despite this support, suggesting that the sample represents persistent DD. Recruitment may also have enriched the ADHD groups for predominantly inattentive presentations and academic difficulties.

Second, despite the large overall clinical sample, the comparatively small TD and ADHD groups reduced power for some comparisons, warranting caution in interpreting null findings as evidence of equivalence. Moreover, approximately half of the DD+ADHD group and two-thirds of the ADHD group were taking prescribed ADHD medication during testing. Although medication use did not differ significantly between these groups, its potential effects on cognitive performance could not be fully evaluated, and cumulative exposure data were unavailable to assess associations with white matter measures.

Finally, the sample was insufficient to examine heterogeneity within DD and ADHD, including ADHD presentations and distinct cognitive profiles within DD. Larger, more balanced samples should test whether the observed cognitive and white matter patterns vary across ADHD presentations and combinations of phonological, broader language, processing-speed, and executive difficulties. Dimensional or data-driven approaches (e.g., Pinheiro-Chagas et al., 2026) may help identify neurocognitive profiles that cross diagnostic boundaries and clarify whether DD+ADHD reflects different combinations of these underlying profiles.

## Ethics approval statement

The study was approved by the UCSF Institutional Review Board and conducted in accordance with the Declaration of Helsinki (World Medical Association, 2013). Parents or legal guardians of children provided written informed consent, and children gave assent. Families received monetary reimbursement for their time, attended a multidisciplinary debriefing session, and received a detailed report of their child’s results with tailored educational recommendations.

## Acknowledgments

We are deeply grateful to the children and families who took part in this study, whose generosity and commitment made this work possible. We thank our partner schools, specifically Charles Armstrong and Chartwell schools, for their unwavering support in facilitating recruitment and assessment. We also thank our research coordinators, whose meticulous work and constant dedication ensured smooth organization, high-quality data collection, and sustained communication with participating families. We further acknowledge the exceptional assistance of UCSF Information Technology, whose technical expertise was essential for implementing, managing, and securely maintaining our large-scale datasets. Finally, we are thankful to the multidisciplinary team at the UCSF Dyslexia Center for their clinical insight, collaborative spirit, and enduring commitment to improving understanding and care for children with learning differences.

## Data and code availability

The datasets analyzed in this study are not publicly available, as the conditions of the study’s ethics approval prohibit the public archiving of anonymized research data. Data generated by the UCSF Dyslexia Center may be requested through the [UCSF MAC Resource Request form](https://memory.ucsf.edu/resources/data). Access may be granted to named individuals in accordance with the ethical requirements governing the reuse of sensitive data. All requests are subject to UCSF review procedures and require submission of a Material Transfer Agreement (MTA), available [here](https://icd.ucsf.edu/material-transfer-and-data-agreements). Requests for commercial use will not be approved. Questions regarding access to the datasets may be directed to Nilgoun Bahar.

