## Supplementary material for "Developmental dyslexia and attention-deficit/hyperactivity disorder in children: cognitive and neuroanatomical mechanisms of co-occurrence": DD_ADHD_supplementary_vsubmitted.pdf

**Corresponding author:** Nilgoun Bahar, Department of Neurology, Dyslexia Center, UCSF, San Francisco, CA, USA. Email: Nilgoun.Bahar@ucsf.edu

**Table S1 (related to Manuscript Section 3.2.2). Statistical model summaries of parent reported BASC subscales.**

| **BASC T-scores** | **Groups** | | | | **Model summary** | ***p*-value** |
|---|---|---|---|---|---|---|
| | **TD** | **DD** | **DD+ADHD** | **ADHD** | | |
| | *M ± SEM* | *M ± SEM* | *M ± SEM* | *M ± SEM* | | |
| **Subscales** | | | | | | |
| Hyperactivity | 45.40 ± 1.68 | 48.88 ± 0.85 | 62.75 ± 1.53 | 66.45 ± 3.63 | DD | .459 |
| | | | | | ADHD | **<.001** |
| | | | | | DD × ADHD | .072 |
| Aggression | 46.45 ± 1.39 | 46.85 ± 0.75 | 53.29 ± 1.21 | 53.80 ± 1.57 | DD | .649 |
| | | | | | ADHD | **<.001** |
| | | | | | DD × ADHD | .785 |
| Conduct Problems | 46.20 ± 1.68 | 45.91 ± 0.66 | 52.62 ± 1.28 | 50.85 ± 1.44 | DD | .936 |
| | | | | | ADHD | **<.001** |
| | | | | | DD × ADHD | .441 |
| Anxiety | 48.05 ± 1.71 | 52.48 ± 1.17 | 54.54 ± 1.29 | 54.05 ± 1.46 | DD | .220 |
| | | | | | ADHD | .056 |
| | | | | | DD × ADHD | .179 |
| Depression | 47.20 ± 1.10 | 49.40 ± 0.93 | 54.91 ± 1.50 | 55.20 ± 1.90 | DD | .800 |
| | | | | | ADHD | **<.001** |
| | | | | | DD × ADHD | .368 |
| Somatization | 46.80 ± 1.99 | 47.56 ± 0.88 | 50.15 ± 1.18 | 52.45 ± 2.90 | DD | .547 |
| | | | | | ADHD | **.018** |
| | | | | | DD × ADHD | .268 |
| Attention Problems | 48.45 ± 2.26 | 49.96 ± 0.90 | 61.68 ± 0.93 | 66.50 ± 1.64 | DD | .068 |
| | | | | | ADHD | **<.001** |
| | | | | | DD × ADHD | **.049** |
| Atypicality | 47.15 ± 1.31 | 47.36 ± 0.64 | 55.24 ± 1.17 | 56.55 ± 1.81 | DD | .347 |
| | | | | | ADHD | **<.001** |
| | | | | | DD × ADHD | .498 |
| Withdrawal | 52.45 ± 2.55 | 50.13 ± 1.04 | 53.34 ± 1.25 | 54.65 ± 2.57 | DD | .258 |
| | | | | | ADHD | **.045** |
| | | | | | DD × ADHD | .716 |
| Adaptability | 54.20 ± 2.02 | 52.28 ± 0.90 | 46.41 ± 1.09 | 43.40 ± 2.26 | DD | .494 |
| | | | | | ADHD | **<.001** |
| | | | | | DD × ADHD | .120 |
| Social Skills | 52.90 ± 2.33 | 53.05 ± 1.00 | 48.88 ± 1.05 | 45.55 ± 2.16 | DD | .205 |
| | | | | | ADHD | **<.001** |
| | | | | | DD × ADHD | .421 |
| Leadership | 51.55 ± 2.18 | 53.32 ± 0.83 | 47.50 ± 1.07 | 45.55 ± 1.57 | DD | .111 |
| | | | | | ADHD | **<.001** |
| | | | | | DD × ADHD | .912 |
| Functional Communication | 52.55 ± 1.78 | 49.31 ± 0.86 | 42.40 ± 1.13 | 43.10 ± 2.18 | DD | .398 |
| | | | | | ADHD | **<.001** |
| | | | | | DD × ADHD | .420 |
| Activities of Daily Living | 52.25 ± 1.74 | 50.96 ± 0.84 | 39.71 ± 1.14 | 38.70 ± 1.82 | DD | .550 |
| | | | | | ADHD | **<.001** |
| | | | | | DD × ADHD | .492 |
| Resiliency | 53.50 ± 1.99 | 52.01 ± 0.91 | 45.12 ± 1.02 | 42.65 ± 2.37 | DD | .477 |
| | | | | | ADHD | **<.001** |
| | | | | | DD × ADHD | .230 |

| | | | | | | |
|---|---|---|---|---|---|---|
| Anger Control | 48.70 ± 1.52 | 49.08 ± 0.92 | 57.75 ± 1.30 | 61.25 ± 2.19 | DD | .160 |
| | | | | | ADHD | **<.001** |
| | | | | | DD × ADHD | .275 |
| Bullying | 45.40 ± 1.24 | 46.04 ± 0.72 | 51.41 ± 1.13 | 53.20 ± 1.89 | DD | .441 |
| | | | | | ADHD | **<.001** |
| | | | | | DD × ADHD | .375 |
| Developmental Social Disorders | 46.85 ± 2.06 | 47.74 ± 0.81 | 55.09 ± 0.96 | 58.85 ± 1.99 | DD | .141 |
| | | | | | ADHD | **<.001** |
| | | | | | DD × ADHD | .126 |
| Executive Functioning | 47.25 ± 1.94 | 48.15 ± 0.83 | 60.38 ± 1.02 | 64.10 ± 1.79 | DD | .082 |
| | | | | | ADHD | **<.001** |
| | | | | | DD × ADHD | .123 |
| Negative Emotions | 48.00 ± 1.45 | 49.61 ± 0.97 | 56.85 ± 1.42 | 60.45 ± 1.55 | DD | .335 |
| | | | | | ADHD | **<.001** |
| | | | | | DD × ADHD | .103 |

*Note.* Mean normed T-scores ± standard errors of the mean (SEM) are shown for each group ($M = 50$, $SD = 10$). Group differences were examined using 2 × 2 factorial ANCOVAs, with developmental dyslexia (DD; yes/no), attention-deficit/hyperactivity disorder (ADHD; yes/no), and their interaction (DD × ADHD) as factors, accounting for sex and age. Significant omnibus group effects are shown in boldface. TD = typically developing; SEM = standard error of the mean; BASC = Behavior Assessment System for Children. See Manuscript Table 3 for statistical details of composite scores.

**Table S2 (related to Manuscript Section 3.3). Normed neuropsychological test results per group and group differences in test performance.**

| **Tests** | **Groups** | | | **Group *p*-value** |
| --- | --- | --- | --- | --- |
| | **DD** | **DD+ADHD** | **ADHD** | |
| | *M ± SEM* | *M ± SEM* | *M ± SEM* | |
| WJ-IV Memory for Words | 95.00 ± 1.40 | 93.12 ± 1.81 | 100.94 ± 3.15 | .119 |
| WJ-IV Sentence Repetition | 96.75 ± 1.23 | 96.19 ± 1.47 | 96.05 ± 2.41 | .941 |
| WISC-IV Digit Span Forwards[1] | 8.62 ± 0.30 | 8.40 ± 0.35 | 10.11 ± 0.49 | .065 |
| WISC-IV Digit Span Backwards[1] | 8.46 ± 0.25 | 8.82 ± 0.32 | 9.26 ± 0.73 | .392 |
| CVLT-C Short Delay Free Recall[2] | 0.02 ± 0.09 | -0.18 ± 0.13 | 0.08 ± 0.25 | .339 |
| WISC-IV Spatial Span Forwards[1] | 8.92 ± 0.31 | 9.07 ± 0.33 | 8.27 ± 0.75 | .580 |
| WISC-IV Spatial Span Backwards[1] | 10.14 ± 0.31 | 9.47 ± 0.37 | 8.60 ± 0.72 | .104 |
| WJ-IV Rapid Picture Naming | 92.31 ± 1.15 | 89.65 ± 1.30 | 90.20 ± 3.12 | .313 |
| WISC-IV Coding[1] | 8.03 ± 0.30 | 6.96 ± 0.31 | 7.68 ± 0.76 | .057 |
| Children’s Color Trails 1 | 90.38 ± 1.97 | 92.76 ± 2.16 | 97.40 ± 3.39 | .272 |
| NEPSY-II Semantic Fluency [3] | 38.08 ± 0.89 | 36.16 ± 1.04 | 40.50 ± 2.38 | .087 |
| D-KEFS Design Fluency[1] | 10.78 ± 0.28 | 11.05 ± 0.35 | 10.50 ± 0.58 | .687 |
| NEPSY-II (Inhibition)[1] | 7.86 ± 0.37 | 7.50 ± 0.33 | 8.88 ± 0.90 | .285 |
| NEPSY-II (Switching)[1] | 8.87 ± 0.39 | 9.22 ± 0.35 | 8.19 ± 0.92 | .486 |
| Children’s Color Trails 2 | 86.55 ± 1.72 | 86.70 ± 1.92 | 86.55 ± 3.47 | .998 |
| Judgment of Line Orientation[2] | -0.46 ± 0.13 | -0.47 ± 0.17 | 0.24 ± 0.19 | .095 |
| Beery Visual-Motor Integration | 93.44 ± 1.24 | 90.15 ± 1.22 | 93.89 ± 3.37 | .166 |

*Note.* Values are presented as mean ± standard error of the mean (SEM). Group differences were examined using analyses of covariance (ANCOVAs), with group (DD, DD+ADHD, ADHD) as the between-subjects factor and sex and age as covariates. Reported $p$ values represent the omnibus main effect of group. Scores are reported as follows: No superscript: Standard scores ($M = 100$, $SD = 15$); [1]Scaled scores ($M = 10$, $SD = 3$); [2]Z-scores ($M = 0$, $SD = 1$).[3]Raw scores due to poor interrater reliability (i.e., judgments about whether successive responses reflected the same vs. different semantic category). DD = developmental dyslexia; ADHD = attention-deficit/hyperactivity disorder; SEM = standard error of the mean; CVLT-C = California Verbal Learning Test–Children’s Version; WJ-IV = Woodcock-Johnson IV; WISC-IV = Wechsler Intelligence Scale for Children–Fourth Edition; NEPSY-II = A Developmental NEuroPSYchological Assessment–Second Edition.

**Table S3 (related to Manuscript Section 3.4.2). Statistical model summaries of non-significant white matter tracts.**

| Tract | df1 | df2 | $p_{FDR}$ |
| --- | --- | --- | --- |
| **Left Posterior Arcuate Fasciculus (pAF)** | | | |
| DD | 1 | 192 | .928 |
| ADHD | 1 | 192 | .403 |
| DD × ADHD | 1 | 192 | .142 |
| **Right Posterior Arcuate Fasciculus (pAF)** | | | |
| DD | 1 | 191 | .931 |
| ADHD | 1 | 191 | .950 |
| DD × ADHD | 1 | 191 | .098 |
| **Left Superior Longitudinal Fasciculus (SLF)** | | | |
| DD | 1 | 192 | .754 |
| ADHD | 1 | 192 | .201 |
| DD × ADHD | 1 | 192 | .797 |
| **Right Frontal Aslant Tract (FAT)** | | | |
| DD | 1 | 192 | .931 |
| ADHD | 1 | 192 | .189 |
| DD × ADHD | 1 | 192 | .321 |
| **Left Inferior Longitudinal Fasciculus (ILF)** | | | |
| DD | 1 | 191 | .931 |
| ADHD | 1 | 191 | .189 |
| DD × ADHD | 1 | 191 | .098 |
| **Left Uncinate Fasciculus (UF)** | | | |
| DD | 1 | 192 | .979 |
| ADHD | 1 | 192 | .201 |
| DD × ADHD | 1 | 192 | .421 |
| **Right Uncinate Fasciculus (UF)** | | | |
| DD | 1 | 194 | .928 |
| ADHD | 1 | 194 | .201 |
| DD × ADHD | 1 | 194 | .098 |
| **Anterior Frontal Corpus Callosum** | | | |
| DD | 1 | 191 | .928 |
| ADHD | 1 | 191 | .072 |
| DD × ADHD | 1 | 191 | .142 |
| **Superior Frontal Corpus Callosum** | | | |
| DD | 1 | 193 | .959 |
| ADHD | 1 | 193 | .126 |
| DD × ADHD | 1 | 193 | .142 |
| **Superior Parietal Corpus Callosum** | | | |
| DD | 1 | 194 | .928 |
| ADHD | 1 | 194 | .173 |
| DD × ADHD | 1 | 194 | .135 |
| **Posterior Parietal Corpus Callosum** | | | |
| DD | 1 | 195 | .931 |

| Tract | df1 | df2 | $p_{FDR}$ |
| --- | --- | --- | --- |
| ADHD | 1 | 195 | .950 |
| DD × ADHD | 1 | 195 | .286 |

*Note.* Values are from factorial ANCOVAs testing the main effects of DD and ADHD and the DD × ADHD interaction on mean fractional anisotropy (FA), accounting for sex, age, estimated total intracranial volume (eTIV), and mean framewise displacement. df1 and df2 denote the numerator and denominator degrees of freedom, respectively. $p_{FDR}$ denotes false discovery rate (FDR)-adjusted p-values. Denominator degrees of freedom vary across tracts because of tract-specific exclusions and/or missing data.

**Table S4 (related to Manuscript Section 3.4.2). Statistical model summaries for follow up mean diffusivity, axial diffusivity, and radial diffusivity in white-matter pathways showing significant DD × ADHD interactions in fractional anisotropy.**

| Tract | *p*-value | Post-hoc comparisons | Estimate | Pairwise *p*s |
| --- | --- | --- | --- | --- |
| **Left Arcuate Fasciculus (AF)** | | | | |
| *Mean diffusivity* | | | | |
| DD | .283 | | | |
| ADHD | .336 | | | |
| DD × ADHD | .414 | | | |
| *Axial diffusivity* | | | | |
| DD | .096 | | | |
| ADHD | .469 | | | |
| DD × ADHD | .273 | | | |
| *Radial diffusivity* | | | | |
| DD | .967 | | | |
| ADHD | .061 | | | |
| DD × ADHD | **.045** | TD < ADHD | 1.55e-05 | **.039** |
| | | DD ~ DD+ADHD | | .902 |
| | | TD ~ DD | | .099 |
| | | ADHD ~ DD+ADHD | | .219 |
| | | DD ~ ADHD | | .318 |
| | | TD ~ DD+ADHD | | .318 |
| **Left Frontal Aslant Tract (FAT)** | | | | |
| *Mean diffusivity* | | | | |
| DD | .177 | | | |
| ADHD | .807 | | | |
| DD × ADHD | .748 | | | |
| *Axial diffusivity* | | | | |
| DD | .143 | | | |
| ADHD | .082 | | | |
| DD × ADHD | .241 | | | |
| *Radial diffusivity* | | | | |
| DD | .310 | | | |
| ADHD | .243 | | | |
| DD × ADHD | .107 | | | |
| **Left Inferior Fronto-occipital Fasciculus (IFOF)** | | | | |
| *Mean diffusivity* | | | | |
| DD | .638 | | | |
| ADHD | .194 | | | |
| DD × ADHD | .193 | | | |
| *Axial diffusivity* | | | | |
| DD | .801 | | | |
| ADHD | .533 | | | |
| DD × ADHD | .716 | | | |
| *Radial diffusivity* | | | | |
| DD | .592 | | | |
| ADHD | **.008** | | | |
| DD × ADHD | **.016** | TD < ADHD | 1.85e-05 | **.008** |
| | | DD ~ DD+ADHD | | .760 |
| | | DD ~ TD | | .064 |
| | | DD+ADHD ~ ADHD | | .100 |
| | | DD ~ ADHD | | .126 |
| | | DD+ADHD ~ TD | | .126 |
| **Right Inferior Longitudinal Fasciculus (ILF)** | | | | |
| *Mean diffusivity* | | | | |
| DD | .664 | | | |
| ADHD | .063 | | | |
| DD × ADHD | .074 | | | |
| *Axial diffusivity* | | | | |
| DD | .486 | | | |

| | | | | |
|---|---|---|---|---|
| ADHD | .901 | | | |
| DD × ADHD | .902 | | | |
| *Radial diffusivity* | | | | |
| DD | .214 | | | |
| ADHD | **.003** | | | |
| DD × ADHD | **.010** | TD < ADHD | 2.17e-05 | **.002** |
| | | DD ~ DD+ADHD | | .662 |
| | | DD ~ TD | | .333 |
| | | DD+ADHD < ADHD | 1.55e-05 | **.007** |
| | | DD < ADHD | 1.71e-05 | **.004** |
| | | DD+ADHD ~ TD | | .239 |
| **Left Frontostriatal pathway** | | | | |
| *Mean diffusivity* | | | | |
| DD | .275 | | | |
| ADHD | .738 | | | |
| DD × ADHD | **.043** | TD ~ ADHD | | .181 |
| | | DD ~ DD+ADHD | | .099 |
| | | DD ~ TD | | .590 |
| | | DD+ADHD < ADHD | 1.19e-05 | .**030** |
| | | DD ~ ADHD | | .445 |
| | | DD+ADHD ~ TD | | .638 |
| *Axial diffusivity* | | | | |
| DD | .521 | | | |
| ADHD | .263 | | | |
| DD × ADHD | .886 | | | |
| *Radial diffusivity* | | | | |
| DD | .255 | | | |
| ADHD | .142 | | | |
| DD × ADHD | **.003** | TD < ADHD | 1.77e-05 | **.014** |
| | | DD ~ DD+ADHD | | .082 |
| | | DD ~ TD | | .180 |
| | | DD+ADHD < ADHD | 1.53e-05 | **.004** |
| | | DD ~ ADHD | | .118 |
| | | DD+ADHD ~ TD | | .802 |
| **Right Frontostriatal pathway** | | | | |
| *Mean diffusivity* | | | | |
| DD | .589 | | | |
| ADHD | .391 | | | |
| DD × ADHD | .665 | | | |
| *Axial diffusivity* | | | | |
| DD | .869 | | | |
| ADHD | .061 | | | |
| DD × ADHD | .398 | | | |
| *Radial diffusivity* | | | | |
| DD | .219 | | | |
| ADHD | .566 | | | |
| DD × ADHD | .060 | | | |

*Note*. DD = developmental dyslexia; ADHD = attention-deficit/hyperactivity disorder. $p$-values in second column correspond to main effects of DD, ADHD, and their interaction, respectively for MD, AD, and RD. Holm-corrected post-hoc pairwise comparisons (columns 3-5) are reported for significant DD × ADHD interaction. Estimates represent adjusted mean differences between the groups. All models included age, sex, eTIV, and in-scanner motion as covariates.

**Table S5 (related to Manuscript Section 3.4.2). Statistical model summaries for follow up mean diffusivity, axial diffusivity, and radial diffusivity in white-matter pathways showing significant main effect of ADHD for fractional anisotropy.**

| Tract | *p*-value |
| --- | --- |
| **Right Superior Longitudinal Fasciculus (SLF)** | |
| *Mean diffusivity* | |
| DD | .361 |
| ADHD | .978 |
| DD × ADHD | .305 |
| *Axial diffusivity* | |
| DD | .208 |
| ADHD | .060 |
| DD × ADHD | .942 |
| *Radial diffusivity* | |
| DD | .856 |
| ADHD | .060 |
| DD × ADHD | .098 |
| **Right Arcuate Fasciculus (AF)** | |
| *Mean diffusivity* | |
| DD | .937 |
| ADHD | .524 |
| DD × ADHD | .193 |
| *Axial diffusivity* | |
| DD | .903 |
| ADHD | .266 |
| DD × ADHD | .910 |
| *Radial diffusivity* | |
| DD | .827 |
| ADHD | .059 |
| DD × ADHD | .087 |
| **Right Inferior Fronto-occipital Fasciculus (IFOF)** | |
| *Mean diffusivity* | |
| DD | .691 |
| ADHD | .440 |
| DD × ADHD | .297 |
| *Axial diffusivity* | |
| DD | .964 |
| ADHD | .130 |
| DD × ADHD | .535 |
| *Radial diffusivity* | |
| DD | .572 |
| ADHD | **.033** |
| DD × ADHD | .066 |

*Note*. DD = developmental dyslexia; ADHD = attention-deficit/hyperactivity disorder. *p*-values correspond to main effects of DD, ADHD, and their interaction, respectively for MD, AD, and RD. Estimates represent adjusted mean differences between the groups. All models included age, sex, eTIV, and in-scanner motion as covariates.

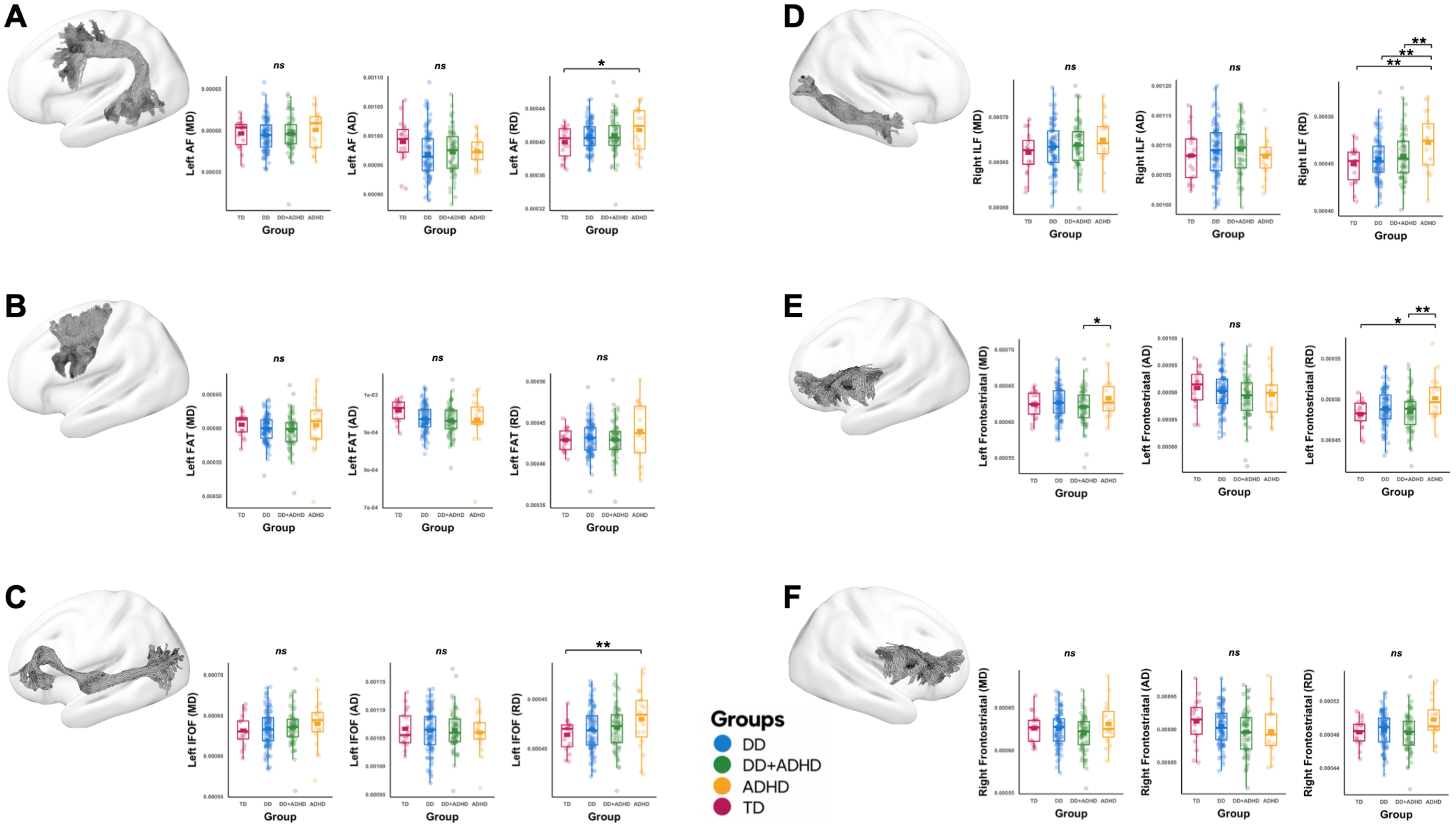


**Figure S1 (related to Section 3.4.2). Follow up mean diffusivity (MD), axial diffusivity (AD), and radial diffusivity (RD) results in white-matter pathways showing significant DD × ADHD interactions in fractional anisotropy.** Boxplots show the median and interquartile range; whiskers represent 1.5 × the interquartile range. Thicker lines inside boxes indicate the means. Asterisks denote post-hoc pairwise group comparisons in cases of significant interaction ($p \leq 0.05$ *, $p \leq 0.01$ **).

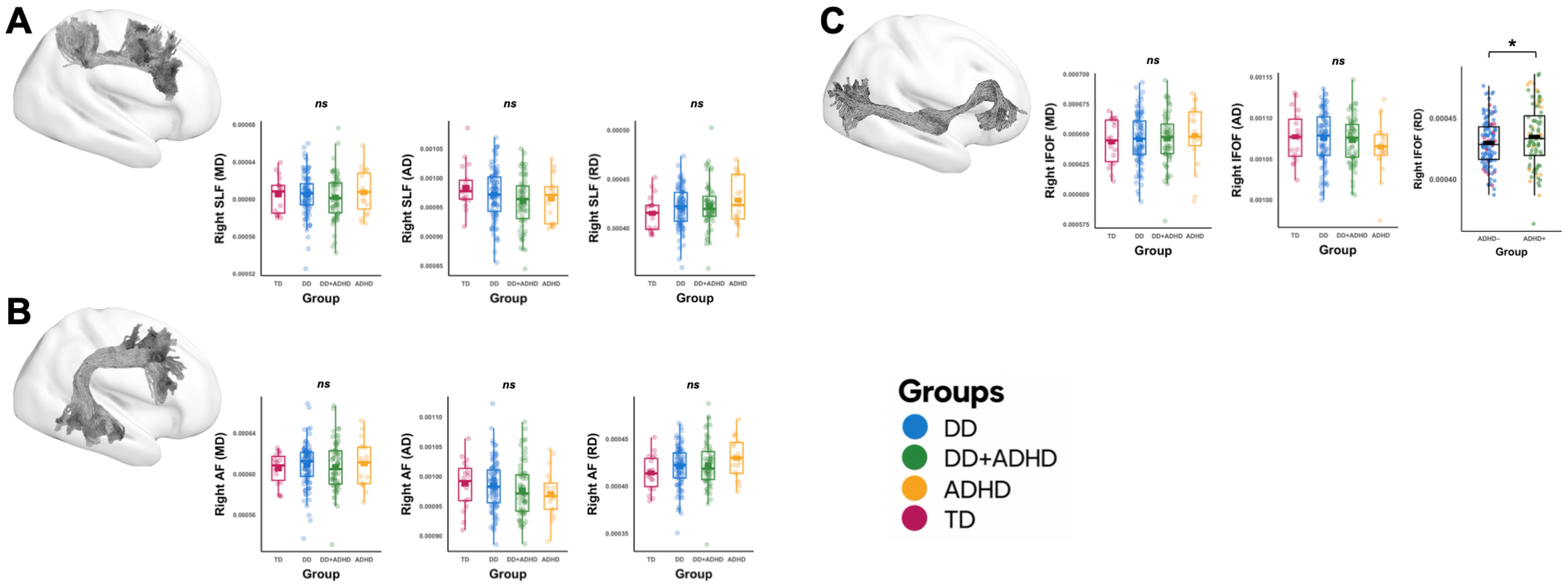


**Figure S2 (related to Section 3.4.2). Follow up mean diffusivity (MD), axial diffusivity (AD), and radial diffusivity (RD) results in white-matter pathways showing a significant main effect of ADHD in fractional anisotropy.** Boxplots show the median and interquartile range; whiskers represent 1.5 × the interquartile range. Thicker lines inside boxes indicate the means. Asterisks denote group comparisons ($p \leq 0.05$ *).

### Appendix A

#### BASC edition and sensitivity analysis

Of the 207 participants, 94 (45.4%) completed BASC-2 and 113 (54.6%) completed BASC-3. The proportion assessed with the BASC-3 was 60.0% in TD (12/20), 47.5% in DD (47/99), 60.3% in DD+ADHD (41/68), and 65.0% in ADHD (13/20). BASC edition did not differ across diagnostic groups, $\chi^2(3) = 4.02$, $p = .259$.

Although the BASC-2 and BASC-3 were standardized using different normative samples, BASC-2 parent-report items were embedded in the BASC-3 standardization forms, allowing corresponding BASC-2 and BASC-3 scores to be derived within the same standardization sample (Reynolds & Kamphaus, 2015). Among children and adolescents aged 6–18 years, mean BASC-3-minus-BASC-2 differences ranged from −1 to +1 $T$-score points for Attention Problems and from −1 to +2 points for Hyperactivity (Reynolds & Kamphaus, 2015, Table 5.13, p. 64).

To determine whether plausible edition-related score differences could affect ADHD classification, we conducted a sensitivity analysis around the $T \geq 60$ symptom-scale threshold. Only one participant crossed a symptom-scale threshold: a participant in the DD group with a BASC-2 Hyperactivity $T$ score of 60 had an estimated BASC-3 $T$ score of 59. This change did not alter the participant’s final ADHD classification. Thus, no participant’s diagnostic group assignment was affected by BASC edition.
